# Switching to dolutegravir transiently increases immune activation and HIV-1 latency reversal

**DOI:** 10.64898/2026.12.17.774801

**Authors:** Sarah N. Gowanlock, J. Natalie Howard, Isabella Sengsouk, Feben Habtehyimer, Jorge Rojas-Vargas, Aggrey Anok, Taddeo Kityamuweesi, Stephen Tomusange, Edward Kankaka, Nora Auma, Julian Dumayas, Mark A. Brockman, Thomas C. Quinn, Elizabeth A. Thompson, Art F.Y. Poon, Ronald M. Galiwango, Steven J. Reynolds, Jessica L. Prodger, Andrew D. Redd

## Abstract

Increased ex vivo HIV-1 outgrowth from peripheral blood mononuclear cells of virologically suppressed Ugandans was previously observed immediately after participants switched to dolutegravir (DTG)-based antiretroviral therapy. Here, we assessed in vivo immune changes associated with the switch and DTG’s effects on latency reversal in vitro. Multiplexed biomarker and flow cytometry analyses identified significant changes in circulating cytokines and the makeup of T and natural killer cell populations, consistent with enhanced immune activation and cytotoxicity following DTG switch. In latency reporter cell lines, DTG pretreatment significantly enhanced HIV reactivation following stimulation. RNA-seq of CD4+ cells from HIV-negative individuals exposed to DTG ex vivo identified PI3K/MAPK and HIF1A/MYC-associated reprogramming alongside reduced WNT signaling as potential mechanisms underlying enhanced reactivation. Together, these findings suggest that switching to DTG alters the immune environment and primes latently infected cells for latency reversal upon stimulation, opening the possibility of utilizing this to augment HIV cure modalities.

## INTRODUCTION

Human immunodeficiency virus type 1 (HIV) remains largely incurable due to the stable integration of proviruses into long-lived resting CD4+ cells, comprising the latent viral reservoir (LVR)^1–3^. These transcriptionally silent infected cells can persist largely undetected by the host immune system. Although antiretroviral therapy (ART) prevents new rounds of infection, it does not eliminate these stably integrated proviruses; therefore, ART interruption typically results in viral rebound within weeks, requiring people with HIV (PWH) to remain on lifelong therapy. Although increased ART access has substantially reduced HIV-associated mortality, higher comorbidities continue to burden this population^4–7^.

Dolutegravir (DTG) is a second-generation integrase strand transfer inhibitor (INSTI) that is highly effective, with faster time to viral suppression, better immunological recovery, and a higher barrier to drug resistance than its non-nucleoside reverse transcriptase inhibitor (NNRTI) predecessors, such as efavirenz (EFV) and nevirapine (NVP)^8–12^. Studies investigating the non-inferiority of DTG-based regimens compared to other ART regimens in low- and middle-income countries resulted in the World Health Organization (WHO) updating guidelines to include DTG as part of first-line ART regimens globally^13–15^. This guidance was extended to transition ART-experienced but INSTI-naïve individuals to DTG-based regimens^16^. While existing studies provide extensive support for the safety and efficacy of DTG-based ART, they offer limited information on the systemic immunological and cellular impact of this switch, especially among ART-experienced individuals^13,17–21^.

Previous work examining changes in the longitudinal reservoir among Ugandan PWH in the Rakai LVR cohort demonstrated a 1.8-fold increase in ex vivo quantitative viral outgrowth assay (QVOA)-associated HIV-1 outgrowth after participants switched to a DTG-based ART regimen consisting of DTG + lamivudine (3TC) + tenofovir disoproxil fumarate (TDF)^22^. This increase was transient, persisting for approximately 6-12 months before returning to pre-DTG levels^22^. Importantly, this increase was exclusive to DTG, showed no significant effects associated with biological sex, occurred without evidence of viral evolution suggesting the increase was not due to viral replication, and occurred irrespective of the pre-switch NNRTI participants were on (EFV or NVP)^22^. While some studies have found no change in total HIV DNA after an NNRTI-to-DTG switch, the LVR is dominated by defective proviruses; therefore, quantifying total DNA is often insufficient to detect subtle changes occurring within the smaller replication-competent LVR (RC-LVR)^23–31^. Importantly, the QVOA relies on the ex vivo reactivation of resting CD4+ T cells; however, previous studies have shown that cellular inducibility is stochastic and not all cells are reactivated with the same efficacy.^24^ Therefore, we hypothesized that the switch from non-INSTI to DTG-based ART may prime CD4+ T cells into a more inducible state, rather than increasing the absolute number of cells harboring provirus.

## RESULTS

### Rakai LVR Cohort participant demographics

In vivo immunological analyses of the circulating cytokine and cellular populations were performed on samples from the Rakai LVR Cohort, which has been described in detail previously^32,33^. Briefly, this cohort consists of ART-suppressed Ugandans, the majority being female (63%). While 77 participants (87.5%) switched to DTG between 2018 and 2020, two (2.2%) switched to DTG before returning to their prior regimen and were therefore excluded from the analyses. Of the remaining 75 participants, most were on EFV-based regimens (57.3%; with two NRTIs) before the DTG switch, and the remainder were on NVP-based ART, and the median duration of ART at the time of study enrollment was 7.1 years (range=1.5-11.7; Table 1).

**Table 1.** Demographic data from the Rakai LVR Cohort.

| Characteristic | n=75 |  |
|---|---|---|
| HIV-1 subtype (n, %) |  |  |
| D | 43 | (57.3%) |
| A1 | 11 | (14.7%) |
| C | 1 | (1.3%) |
| Recombinant | 16 | (21.3%) |
| No subtype determined | 4 | (5.3%) |
| Age at baseline, years | 42.5 | (26.6-59.6) |
| Time on ART at baseline, years | 7.6 | (1.5-11.7) |
| Sex |  |  |
| Female | 46 | (61.3%) |
| Male | 29 | (38.7%) |
| Nadir CD4, cell/mm3 | 188 | (4-939) |
| Unknown | 1.0 | (1.3%) |
| Pre-ART viral load, log<sub>10</sub> copies/mL | 4.6 | (2.9-6.2) |
| Unknown | 15 | (20.0%) |
| Observation time, years | 7.2 | (0.8-7.5) |
| Pre-DTG | 3.3 | (3.1-3.4) |
| Post-DTG | 3.9 | (3.7-4.1) |
| Pre-DTG visits | 3.0 | (1.0-5.0) |
| Post-DTG visits | 3.0 | (0.0-3.0) |

Median and range are presented.

### Dolutegravir switch is associated with altered plasma soluble immune mediators

We first performed a retrospective analysis, measuring 38 soluble immune mediators in longitudinal plasma samples obtained from virologically suppressed PWH in the Rakai LVR cohort who switched to DTG (n=393 samples, median=5 time points per participant, range=2-6; Meso Scale Discovery, Gaithersburg, MD). Of these, 202 samples were collected pre-DTG (51%), 67 between 0-1-year post-DTG switch (17%), and 124 >1-year post-switch (32%).

Analyte-specific mixed-effects models (MEM) were fit using log_10_-transformed plasma concentrations, with Akaike’s information criterion (AIC)-guided model selection to evaluate candidate fixed effects including DTG status (represented as a factor variable with three levels: pre-, 0-1-year post-, or >1-year post-switch), age, sex, and years on ART, with repeated sampling by participant included as a random effect (Table S1). The effect of DTG switch was retained for 74% of analytes (Data S1).

Within the first year after switching to DTG, pro-inflammatory and T-cell-polarizing mediators TNFα, IFNγ, IL-12, and IL-17 significantly increased compared to pre-DTG levels. Markers associated with T-cell activation and immune regulation also increased, with higher levels of IL-2Rα, IL-10, CTLA-4, soluble PD-1 epitopes 1 and 2 (sPD-1-E1/2), and soluble TIM-3 (sTIM-3), whereas soluble CD40L (sCD40L) decreased. Cytotoxic effector molecules Granzyme B (GzB) and perforin increased. In contrast, chemokines IL-8 and RANTES/CCL5 decreased, as did the cell-survival factor Bcl-2. WNT- and tissue-remodeling-associated proteins also changed, with increased Sclerostin and decreased DKK-1 and CCN1 (Figure 1 and S1; all adjusted p-values [p_adj_] <0.05).

**Figure 1.**
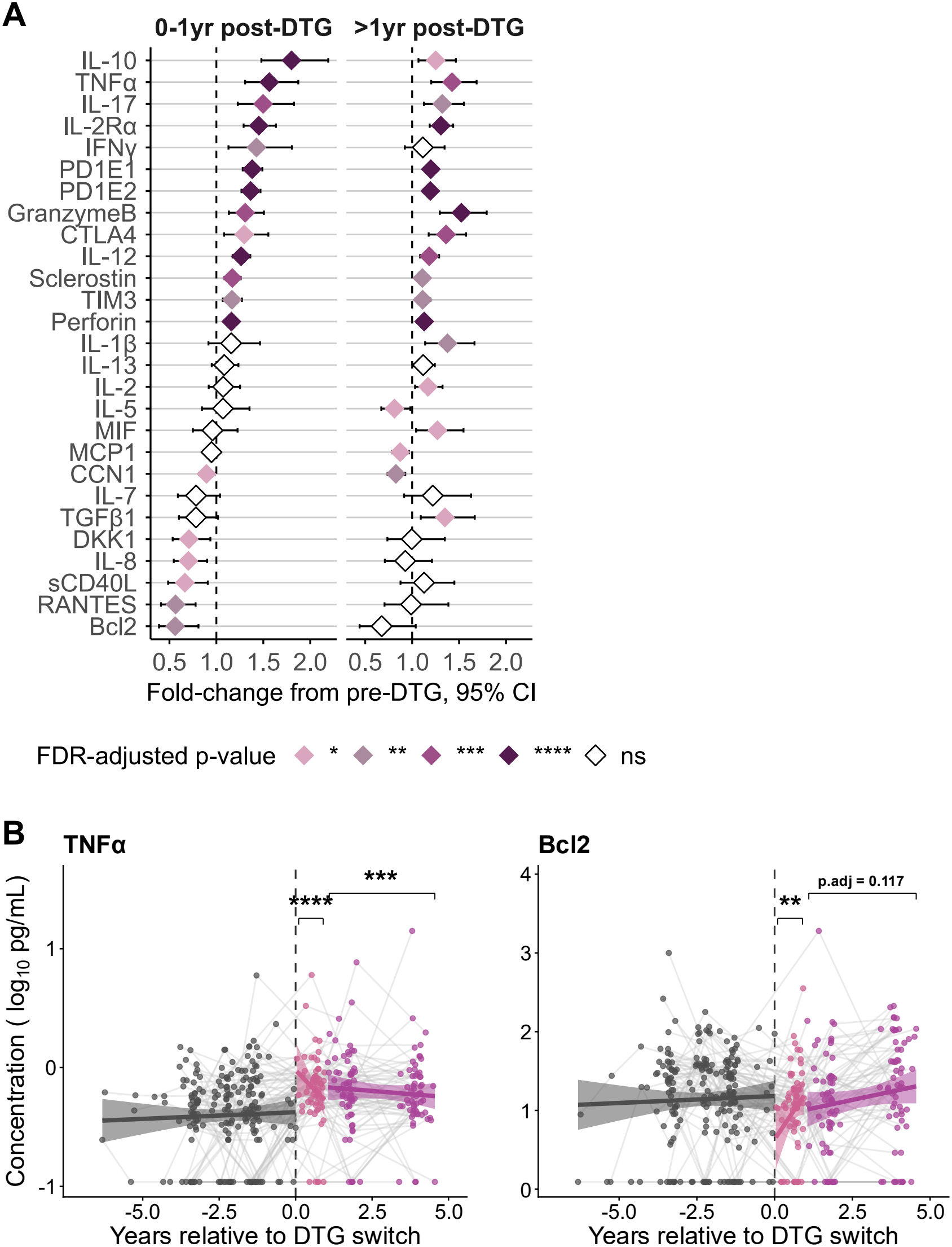
Dolutegravir switch is associated with increased circulating markers of immune activation, cytotoxicity, and regulation. **(A)** Forest plots of fold-changes in plasma soluble immune markers at 0-1-year and >1-year post-DTG switch, relative to pre-DTG. Diamonds indicate fold-change (β), horizontal bars indicate 95% confidence intervals, and colors indicate significance levels. **(B)** Longitudinal plasma TNFα and Bcl2 concentrations relative to DTG switch. Points represent individual measurements, with lines connecting longitudinal samples from the same participant. Solid lines indicate fitted regression trends with 95% confidence intervals within each DTG-relative time period (shaded). All p-values were adjusted using the Benjamini–Hochberg procedure. (Legend: ****p_adj_<0.0001, ***p_adj_<0.001, **p_adj_<0.01, *p_adj_<0.05).

More than one year after the DTG switch, TNFα, IL-12, and IL-17 remained elevated, while IL-1β, IL-2, and MIF increased relative to pre-DTG levels. TGF-β1 increased significantly, and IL-2Rα, IL-10, CTLA-4, PD-1-E1/2, TIM-3, GzB, and Perforin remained elevated. CCN1 remained reduced, and Sclerostin stayed elevated relative to pre-DTG levels (all p_adj_<0.05; Figure 1 and S1).

### PWH experience a transient increase in immune effector cells post-DTG switch

We next sought to examine the effects of switching to DTG on immune cell populations within the subset of individuals who were previously identified^22^ as having significant increases in their QVOA-derived infectious units per million resting CD4+ cells (IUPM) post-DTG (n=13; hereafter referred to as ’responders’), in parallel with a subset of individuals who showed a non-significant decrease in their IUPM (n=11; hereafter referred to as ’controls’; Table S2). Using multiparametric spectral flow cytometry (Table S3, Figure S7), we examined phenotypic changes in peripheral blood mononuclear cells (PBMCs) from these participants, with samples selected from time points before the DTG switch, 0-1-year post-DTG switch, and >1-year post-DTG switch (n=76 samples).

We performed AIC-model-selection-guided MEM on log_10_-transformed population frequencies, expressed relative to the appropriate parent population, considering DTG status, age, sex, years on ART, QVOA response group (responders versus controls), and the interaction of DTG status and QVOA group as candidate fixed effects, with repeated sampling by participant included as a random effect (Table S4). We explored temporal changes in cellular subsets for populations in which the DTG switch, QVOA group, or their interaction was retained in the AIC-optimized MEM. The DTG switch was included for 11 of 14 variables tested (79%), including one model containing the interaction between DTG switch and QVOA response group, while 4 of 14 variables retained the QVOA group as an independent fixed effect (28.6%; Figure 2A and S2; Data S2).

**Figure 2.**
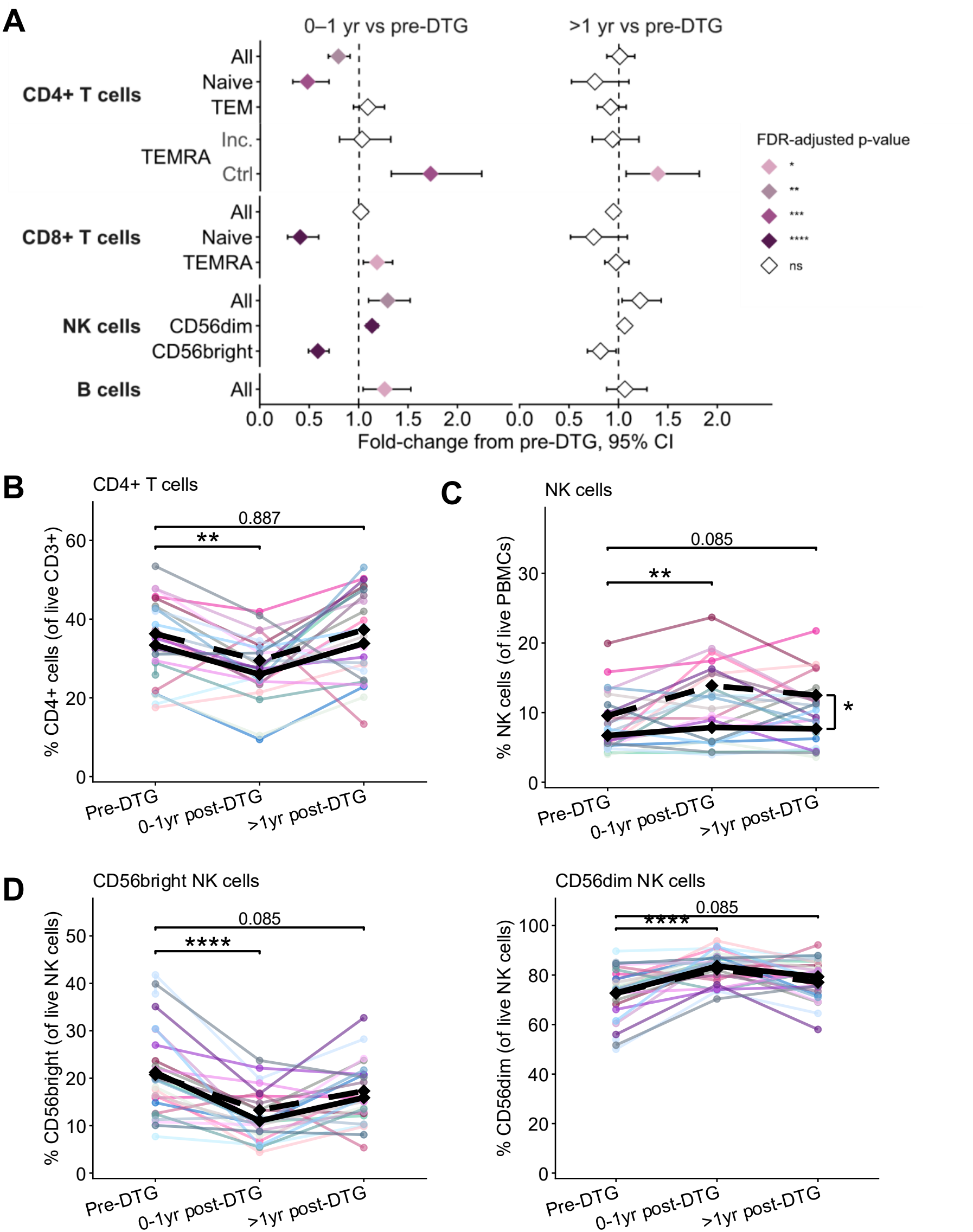
People with HIV experience a transient increase in immune effector cells post-DTG switch. **(A)** DTG-associated change in in vivo immune cell populations. Diamonds represent the mixed-effects model fixed-effect estimate (β) fold-change from pre-DTG. For markers retaining the interaction effect of DTG status and QVOA response group, group-specific fold-change estimates are shown separately. **(B-D)** Temporal participant data for corresponding cell populations (CD4+ T cells [B], NK cells [C], and CD56^bright^ and CD56^dim^ NK cells [D]) identified above. The black dashed line represents the mean proportion of the respective cell population over time in the QVOA responder group (pink), whereas the solid line represents the mean proportion in the control group (blue). All p-values were adjusted using the Benjamini–Hochberg procedure (****p_adj_<0.0001, ***p_adj_<0.001, **p_adj_<0.01, *p_adj_<0.05).

Considering all participants (n=24), we observed a significant decrease in the CD4+ T cell population from pre-switch to 0-1-year post-switch (fold-change [FC]=0.79, 95% confidence interval [CI]=0.69-0.91, p_adj_<0.01; Figure 2B), which returned to pre-DTG levels >1-year after the switch (FC=1.01, CI=0.88-1.16, p_adj_=0.89). Within the CD4+ T cell population, the proportion of naïve cells decreased 0.48-fold within the first year after DTG initiation (CI=0.33-0.70, p_adj_<0.001). CD4+ terminally differentiated effector memory T cells re-expressing CD45RA (TEMRA) exhibited a QVOA-group-dependent response to DTG, with a significant DTG status-by-QVOA response group interaction. Among controls, the proportion of CD4+ TEMRA cells increased 1.72-fold within the first year post-DTG (CI=1.33-2.24, p_adj_<0.01), whereas no detectable change occurred among the responders (FC=1.03, CI=0.80-1.32, p_adj_=0.82). Responders also had a larger CD4+ T central memory (TCM) population than controls (FC=1.26, CI=1.05-1.52, p_adj_<0.05; Figure S2).

While the overall proportion of CD8+ T cells did not change post-DTG switch, compartment-level changes were similar to those observed in CD4+ T cells, with reduced CD8+ naïve cells (FC=0.41, CI=0.28-0.60, p_adj_<0.001) and an increased proportion of TEMRA cells (FC=1.19, CI=1.05-1.34, p_adj_<0.05; Figure S2) within the first year post-DTG. In addition, the overall B cell population increased during this period (FC=1.26, CI=1.04-1.53, p_adj_<0.05; Figure 2A).

Natural Killer (NK) cells significantly increased 0–1-year post-DTG relative to pre-DTG levels (FC=1.29, CI=1.10-1.52, p_adj_<0.01). Importantly, the QVOA response group was significantly associated with NK cell abundance, with responders having a 1.60-fold larger NK cell population than controls (CI=1.20-2.13, p_adj_<0.05; Figure 2C), irrespective of the DTG-associated time period. Post-hoc analyses of differences in NK cell populations between the two groups by DTG status showed that responders had 1.36-, 1.84-, and 1.65-fold higher NK cell populations at time points prior to, 0-1-year post-, and >1-year post-DTG switch, respectively (pre-DTG p_adj_=0.083, post-DTG all p_adj_<0.01), compared to controls. The early increase in the overall NK cell population was significant for the responder group (FC=1.49 from pre-DTG, CI=1.19-1.88, p_adj_<0.01), but not among the control participants (FC=1.10, CI=0.87-1.40, p_adj_=0.41; Figure S2). Finally, considering all participants, the proportion of cytotoxic effector CD56^dim^ NK cells increased 1.14-fold within the first year post-DTG (CI=1.08-1.20, p_adj_<0.001), while immunoregulatory CD56^bright^ NK cells decreased (FC=0.59, CI=0.49-0.70, p_adj_<0.001; Figure 2D).

### DTG switch is associated with altered stimulation-induced T cell responsiveness ex vivo

We hypothesized that switching to DTG might make immune cells more likely to shift to an effector phenotype upon stimulation. To test this, we performed a stimulation assay on PBMCs from the same individuals described above. Briefly, thawed PBMCs were stimulated with αCD3/CD28 beads overnight. The next day, samples were stained for flow cytometry using a T cell activation antibody panel (Table S5, Figure S8). Sample viability post-stimulation was assessed, and samples with <500 live, CD3+ events (n=10/76) were excluded from downstream analysis. Expression of the pro-inflammatory cytokines IFNγ, TNFα, and IL-2 was calculated as a proportion of their respective parent population (CD3+CD4+ or CD3+CD8+) to measure changes in the quality of effector responses, whereas TIM-3, PD-1, and resting CD4+ cells were calculated as a proportion of the total live CD3+ population to capture changes in the total size of the exhausted cell pool between the groups.

Of the 11 variables tested, DTG status was retained as a fixed effect for all markers (100%), while QVOA response group was retained for three (27%; Figure S3; Table S6). The interaction between DTG status and QVOA response group was also retained for two of these variables (18%; Figure 3A), and temporal changes were examined (Data S3).

**Figure 3.**
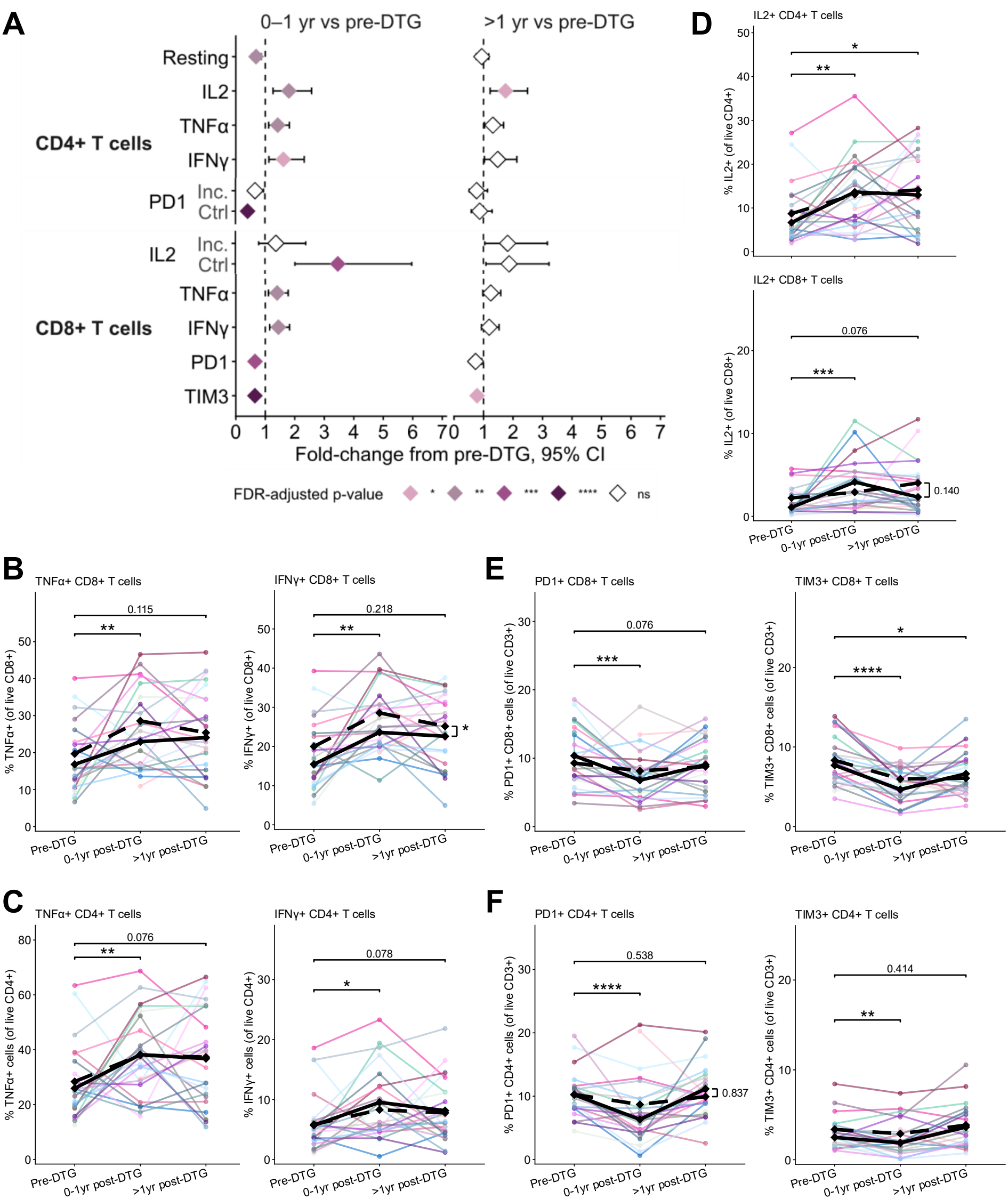
DTG switch is associated with altered stimulation-induced T cell responsiveness ex vivo. **(A)** DTG-associated changes in markers of T cell effector functions and exhaustion post-stimulation. Diamonds indicate MEM fixed-effect estimates (β) as fold-change from pre-DTG levels at 0-1-year or >1-year post-DTG. For markers retaining the interaction effect of DTG status and QVOA response group, group-specific fold-change estimates are shown separately. **(B-F)** Temporal participant data for corresponding cell populations (TNFα+ and IFNγ+ CD8+ T cells [B], TNFα+ and IFNγ+ CD4+ T cells [C], IL2+ CD4+ and CD8+ T cells [D], PD-1+ and TIM-3+ CD8+ T cells [E], and PD-1+ and TIM-3+ CD4+ T cells [F]) identified above. The black dashed line represents the mean proportion of the respective cell population over time in the QVOA responder group (pink), whereas the black solid line represents the mean proportion in the control group (blue). All p-values were adjusted using the Benjamini–Hochberg procedure (****p_adj_<0.0001, ***p_adj_<0.001, **p_adj_<0.01, *p_adj_<0.05).

Following stimulation, the proportion of IFNγ+CD8+ T cells increased 1.45-fold between the pre-switch and 0-1-year post-switch timepoints (CI=1.15-1.82, p_adj_<0.01), and TNFα+CD8+ T cells increased 1.40-fold (CI=1.11-1.78, p_adj_<0.01; Figure 3B). Similarly, the proportion of IFNγ+ and TNFα+ CD4+ T cells increased 1.61-fold and 1.42-fold, respectively, 0-1-year post-DTG (CI=1.12-2.23 and 1.11-1.82, respectively, both p_adj_<0.05; Figure 3C). The proportion of IL-2+ CD4+ and CD8+ T cells increased and remained elevated post-switch, with IL-2+CD4+ T cells rising 1.80-fold 0-1-year post-DTG (CI=1.26-2.57, p_adj_<0.01) and remaining elevated after 1-year (FC=1.75, CI=1.22-2.49, p_adj_<0.05; Figure 3D). CD8+ IL-2 expression showed a QVOA-group-dependent temporal pattern. Among controls, the proportion of IL-2+CD8+ T cells significantly increased 3.47-fold 0-1-year post-DTG (CI=2.01-5.97, p_adj_<0.001; Figure S3B). In contrast, no significant post-DTG changes in IL-2+CD8+ T cells were detected among responders (FC=1.37, CI=0.79-2.38, p_adj_=0.30 and FC=1.82, CI=1.05-3.17, p_adj_=0.055, for 0-1-year post- and >1-year post-DTG, respectively).

The proportions of CD4+ and CD8+ T cells expressing exhaustion and regulatory markers PD-1 or TIM-3 decreased 0-1-year after switching to DTG. Compared to pre-DTG, TIM-3+CD8+ T cells decreased 0.65-fold 0-1-year post-DTG switch (CI=0.56-0.76, p_adj_<0.001) and 0.78-fold >1-year post-DTG (CI=0.67-0.91, p_adj_<0.05; Figure 3E). Additionally, changes in the proportions of PD-1+CD4+ T cells varied by QVOA response group, with control participants experiencing a reduction 0-1-year post-DTG compared with pre-DTG levels (FC=0.41, CI=0.29-0.59, p_adj_<0.001; Figure 3F). In contrast, the corresponding decrease among responders did not remain significant after multiple-comparison adjustment (FC=0.66, CI=0.46-0.95, p_adj_=0.053). Neither group showed differences in the PD-1+CD4+ T cell population 0-1-year post-DTG compared with pre-DTG levels. Unlike CD4+ T cells, DTG status, but not QVOA response group, influenced the proportion of PD-1+CD8+ T cells, with a population-wide decrease of 0.65-fold at 0-1-year post-DTG (CI=0.53-0.79, p_adj_<0.001; Figure 3E). TIM-3+ CD4+ T cells decreased by 0.59-fold across all participants at 0-1-year post-DTG (CI=0.42-0.82, p_adj_<0.01; Figure 3F). Neither decrease was maintained at >1-year post-DTG. Finally, the overall proportion of resting CD4+ T cells decreased 0.69-fold from 0-1-year post-DTG (CI=0.55-0.86, p_adj_<0.01; Figure S3).

### DTG selectively primes latent HIV reporter cells for enhanced TNFα-induced reactivation

We next asked whether DTG could alter the inducibility of latent HIV transcription in vitro, using two HIV latency reporter cell lines^34^. CEM-derived A*02 T cell clones (C-Lat) and Jurkat-derived T cell clones (J-Lat 10.6) each contain a single integrated NL4.3ΔEnv provirus, in which green fluorescent protein (GFP) reports LTR-driven transcriptional activation. In J-Lat cells, *nef* is replaced by GFP, whereas in C-Lat cells, *nef* is conjugated to GFP, preserving its function (Figure 4A).

**Figure 4.**
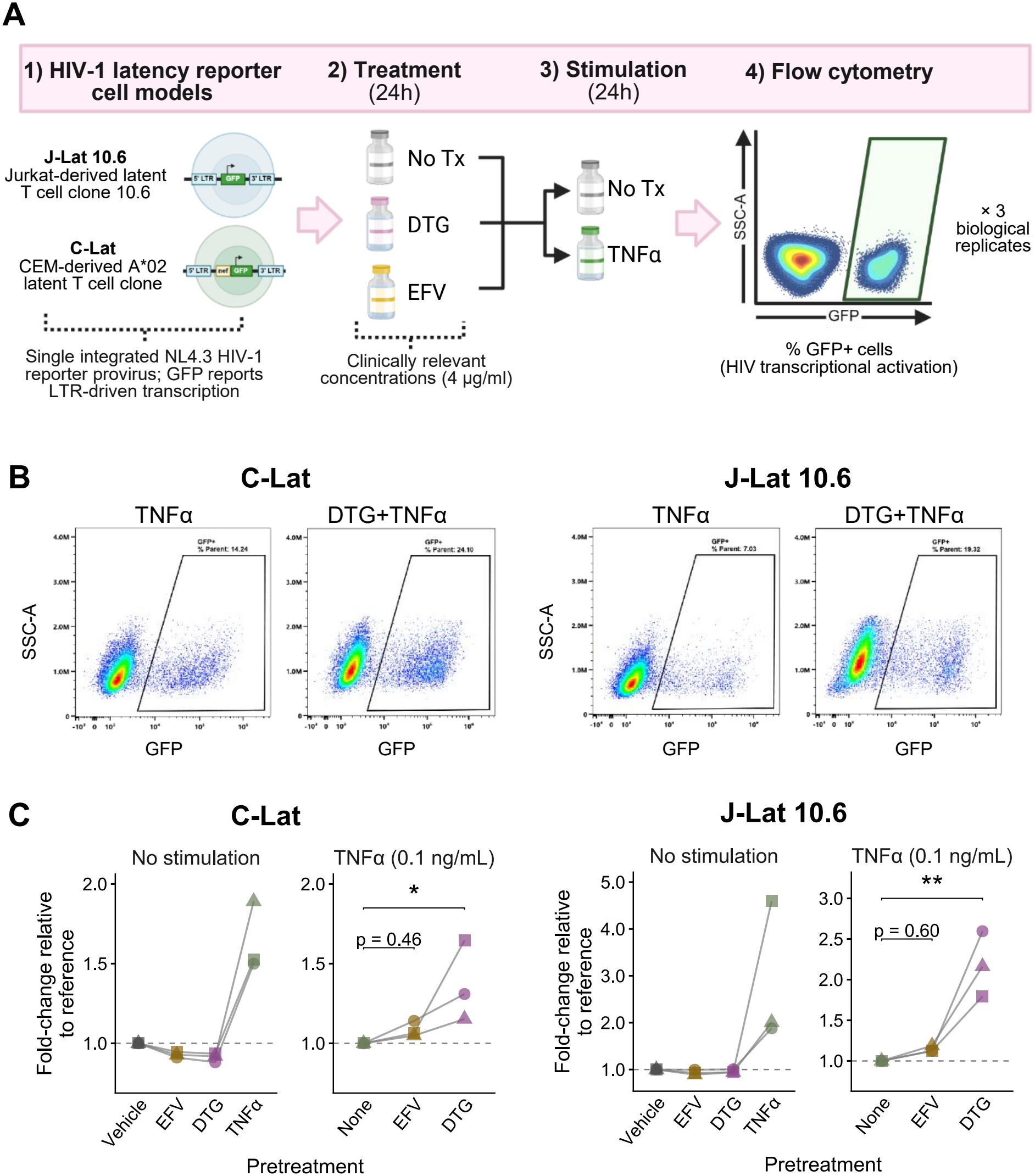
DTG selectively primes latent HIV reporter cells for enhanced TNFα-induced reactivation. **(A)** Schematic of the in vitro latency reactivation experimental design, created using BioRender (https://biorender.com). **(B)** Representative flow plots of GFP+ C-Lat and J-Lat 10.6 cells following TNFα stimulation (0.1 ng/mL) with or without dolutegravir (DTG) pretreatment (4 μg/mL). Cellular events were gated based on size/granularity, pulse area/height scale (singlets), viability dye exclusion, and GFP expression. **(C)** Quantification of GFP+ C-Lat and J-Lat 10.6 cells following vehicle, EFV, or DTG pretreatment, with or without TNFα stimulation. Points represent independent biological replicates, with experiments denoted by shape. (****p_adj_<0.0001, ***p_adj_<0.001, **p_adj_<0.01, *p_adj_<0.05).

Under unstimulated conditions, neither DTG nor EFV increased basal GFP expression at clinically relevant concentrations (4 μg/mL). Both EFV and DTG caused very small but statistically significant decreases in GFP signal relative to vehicle in C-Lat cells (EFV: FC=0.93, CI=0.89-0.97; DTG: FC=0.91, CI=0.87-0.95; both p_adj_<0.001). In J-Lat 10.6 cells, neither DTG nor EFV significantly altered unstimulated GFP expression (EFV: FC=0.95, CI=0.84-1.06, p_adj_=0.25; DTG: FC=0.97, CI=0.86-1.08, p_adj_=0.34).

In contrast, pretreatment with DTG, but not EFV, significantly enhanced the magnitude of TNFα-induced GFP expression in both T cell latency reporter models (Figure 4B). Specifically, DTG pretreatment of C-Lat cells increased the TNFα-induced latency reversal response by 1.37- and 1.35-fold at TNFα concentrations of 0.1 and 0.3 ng/mL, respectively (both p_adj_<0.05), relative to TNFα stimulation without antiretroviral pretreatment. Similarly, J-Lat 10.6 cells pretreated with DTG exhibited a significantly enhanced GFP response, with TNFα stimulation inducing 2.18- and 1.62-fold higher GFP expression compared to TNFα alone. In contrast to DTG, EFV pretreatment did not significantly alter TNFα-induced GFP expression at either stimulation level in either cell line (Figure 4C and S4).

### DTG pretreatment increased HIV-derived RNA following TNFα stimulation in C-Lat and J-Lat 10.6 latency models

To investigate transcriptional mechanisms by which DTG may alter cellular inducibility, we performed mRNA sequencing of C-Lat, J-Lat 10.6, and uninfected primary CD4+ T cells from HIV-negative individuals (Figure 5A; Data S4). Consistent with the GFP reporter assays, DTG pretreatment significantly enhanced TNFα-induced HIV transcripts relative to no pretreatment in C-Lat (FC=2.57, CI=1.78-3.71, p_adj_<0.001) and J-Lat 10.6 cells (FC=3.71, CI=2.56-5.36; p_adj_<0.001), whereas EFV had no significant effect (Figure S5).

**Figure 5.**
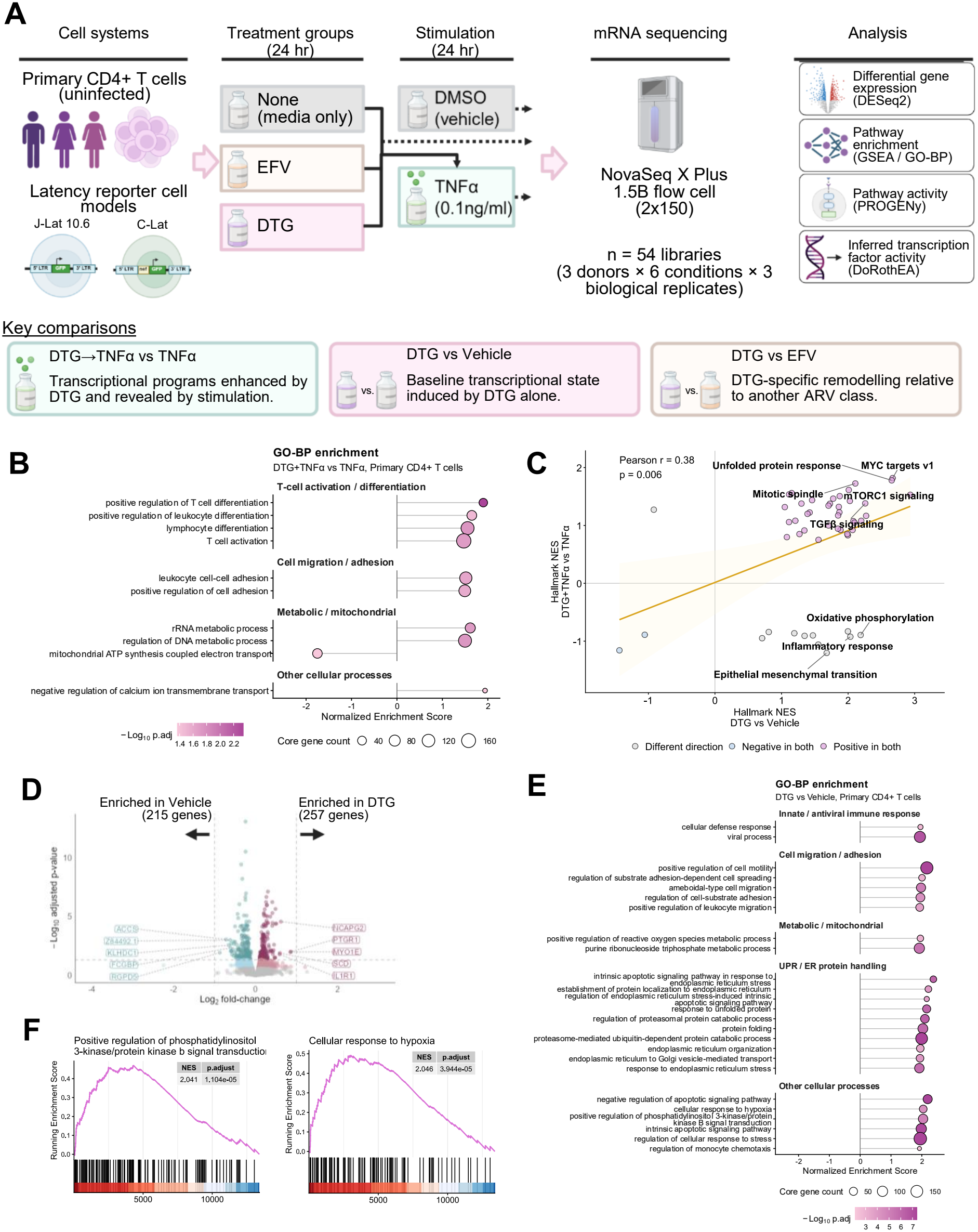
DTG induces coordinated metabolic and immune-associated transcriptional remodeling in uninfected primary CD4+ T cells. **(A)** Schematic of the in vitro RNA-seq experimental design and analysis workflow, created using BioRender (https://biorender.com). **(B)** GSEA using standard GO-BP terms to define enriched biological programs in primary uninfected CD4+ T cells pretreated with DTG and followed by TNFα stimulation, compared to TNFα stimulation alone. **(C)** Correlation of normalized enrichment scores for Hallmark gene sets between the unstimulated vehicle-versus-DTG and the TNFα-versus-DTG+TNFα contrasts. Each point represents one Hallmark gene set. **(D)** Volcano plot for primary uninfected CD4+ T cells treated with DTG-versus-vehicle (log_2_ fold-changes in DESeq2 genes from three donors). Genes significantly enriched with DTG treatment are dark pink, and vehicle-enriched genes are dark teal. Lighter shades denote nominal significance (unadjusted p<0.05) that did not meet the Benjamini-Hochberg-adjusted significance threshold. The top five differentially expressed genes in each direction, ranked by p_adj_ and fold-change, are annotated. **(E)** GSEA using standard GO-BP terms to define enriched biological programs from (A). **(F)** Representative running enrichment score (RES) plots from (B). Black vertical ticks denote pathway genes across the ranked gene list, and the RES trace shows their cumulative contribution to pathway enrichment across genes ranked by DESeq2 between DTG and vehicle. Insets indicate NES and adjusted p-values. All p-value adjustments were performed using the Benjamini-Hochberg method. Red and blue shading indicate positive and negative gene-ranking statistics, respectively.

### DTG pretreatment reshapes the transcriptional response to TNFα

To investigate DTG-associated host-cell transcriptional changes that occurred independent of proviral integration site influence or immortalized cell-line-specific characteristics, we focused subsequent analyses on the uninfected primary CD4+ T cells. In the DTG+TNFα versus TNFα contrast, 629 genes showed nominal differential expression (unadjusted p<0.05), but only two noncoding genes (RAB4B-EGLN2 and AC023509.1) remained significant after false-discovery rate (FDR) correction (Data S5). Using the full ranked gene list, Gene Set Enrichment Analysis (GSEA) identified significant enrichment of Gene Ontology Biological Process (GO-BP) programs involved in T cell and leukocyte activation/differentiation, migration/adhesion, metabolic regulation, and calcium-regulatory processes in cells treated with DTG+TNFα versus TNFα (Figure 5B, Data S6-7). Hallmark enrichment scores were positively correlated between the DTG-versus-vehicle and DTG+TNFα-versus-TNFα contrasts (Pearson r=0.38, p<0.01), with 78% of pathways retaining directional enrichment (Figure 5C).

### DTG induces coordinated metabolic and immune-associated transcriptional remodeling in uninfected primary CD4+ T cells

Next, we examined the baseline transcriptional state induced by DTG without TNFα stimulation. Compared with vehicle, DTG treatment significantly altered 472 genes (257 upregulated, 215 downregulated; all p_adj_<0.05; Figure 5D). GO-BP GSEA revealed DTG-specific enrichment of metabolic and mitochondrial programs involved in ATP/nucleotide metabolism, glycolysis, oxidative phosphorylation, and reactive oxygen species regulation, alongside lipid/cholesterol homeostasis and unfolded protein response (UPR)/endoplasmic reticulum (ER) protein-handling pathways (Figure 5E-F).

Importantly, in the absence of TNFα stimulation, DTG treatment enriched immune-associated processes involving T cell activation/differentiation, cytokine and innate antiviral signaling, leukocyte migration, and cell adhesion. Leading-edge analysis identified several DESeq2-supported differentially expressed genes that significantly contributed to multiple metabolic, cytoskeletal, and immune-associated pathways, emphasizing the overlap in transcriptional programs induced by DTG (Figure 6A; Data S8). Although few immune activation- and antigen-presentation-associated genes were downregulated, the observed pathway-level enrichment reflects broader coordinated transcriptional changes across immune-associated gene sets rather than changes driven by a few individual dominant genes.

**Figure 6.**
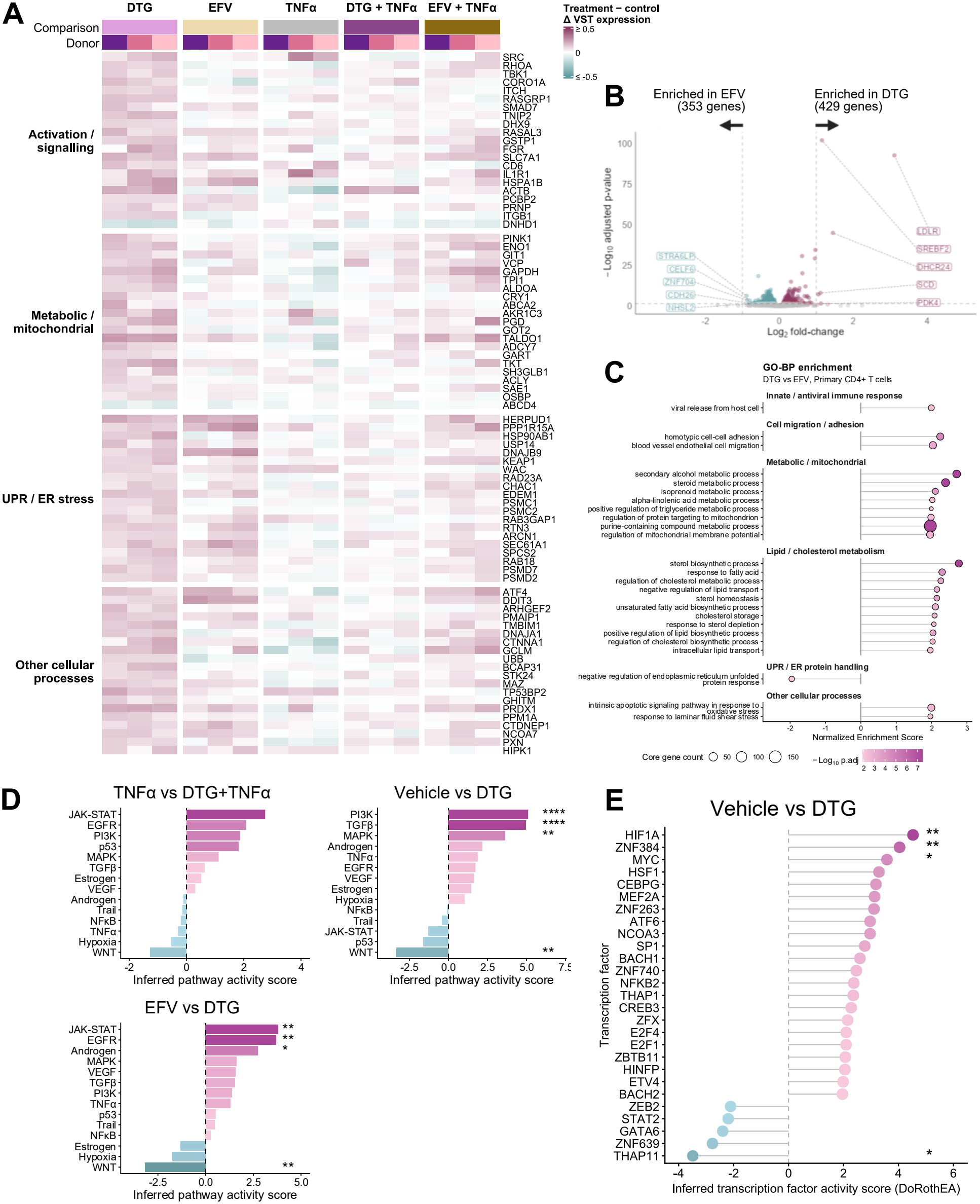
DTG induces a distinct transcriptional state driven by candidate PI3K/MAPK– HIF1A/MYC regulatory axes. **(A)** Within-donor changes in variance-stabilized (ΔVST) expression for the indicated treatment group, relative to untreated or TNFα-only cells. Values were capped at ±0.5 for visualization. Columns denote individual donors. Labeled genes were identified as leading-edge genes for the DTG-versus-vehicle contrast (p_adj_<0.05). P-value adjustments were performed using the Benjamini-Hochberg procedure. **(B)** Volcano plot for primary uninfected CD4+ T cells treated with DTG versus EFV (log_2_ fold-changes in DESeq2 genes). Genes significantly enriched with DTG treatment are dark pink, and EFV-enriched genes are dark teal. Lighter shades denote genes with nominal significance (unadjusted p<0.05) that did not meet the Benjamini-Hochberg-adjusted significance threshold. The top five differentially expressed genes in each direction, ranked by p_adj_ and fold-change, are annotated. **(C)** GSEA using standard GO-BP terms to define enriched biological programs from (A). **(D-E)** Inferred pathway (PROGENy [D]) and transcription factor (TF; DoRothEA [E]) activity in primary uninfected CD4+ T cells. Pathways/TFs with an unadjusted p<0.05 are shown. Positive scores indicate greater inferred activity in the DTG-treated group (pink) and negative scores in the reference group (blue). Color shading reflects the magnitude of the Benjamini-Hochberg-adjusted p-value (****p_adj_<0.0001, ***p_adj_<0.001, **p_adj_<0.01, *p_adj_<0.05).

### DTG and EFV induce distinct transcriptional states despite shared ER-stress signatures

Direct comparison of DTG- and EFV-treated cells without subsequent TNFα stimulation identified 782 differentially expressed genes (429 upregulated in DTG, 353 upregulated in EFV, all p_adj_<0.05; Figure 6B), demonstrating that the DTG-associated transcriptional state was distinct from that induced by EFV. The clearest divergence involved ER stress and protein handling responses (Figure 6C; Data S9). Although several chaperone and protein-folding genes were higher in DTG-treated cells, select canonical UPR/ER-stress-associated leading-edge genes were significantly higher with EFV treatment (Data S10). Notably, among the differentially expressed leading-edge genes, those that increased following EFV treatment were exclusive to UPR/ER protein-handling pathways, supporting preferential engagement of canonical ER-stress programs by EFV. Additionally, the two antiretrovirals demonstrated differences in metabolic and mitochondrial enrichment, highlighting the divergence across bioenergetic and biosynthetic metabolism. Finally, DTG showed significantly enriched T cell activation/differentiation and cell migration/adhesion programs relative to EFV, supporting enhanced activation, inflammatory signaling, and cytoskeletal/migration associated pathways. Taken together, these data demonstrate two distinct antiretroviral-associated transcriptional states: EFV preferentially engaged canonical UPR/ER-stress programs, whereas DTG showed stronger coordinated enrichment of lipid and sterol metabolism, broader metabolic programs, and immune- and cytoskeletal-associated processes.

### PROGENy and DoRothEA identify candidate PI3K/MAPK–HIF1A/MYC regulatory axes underlying DTG-associated priming

To define candidate upstream signaling and regulatory pathways that may mediate DTG-associated transcriptional priming, we integrated pathway and transcription factor (TF) activity inference with the GO-BP leading-edge gene analysis. PROGENy signaling pathway activity inference identified increased PI3K, MAPK, and TGFβ in DTG-treated primary CD4+ T cells compared to vehicle, alongside decreased WNT-associated pathway activity (Figure 9A; Table S7).

To identify transcriptional regulators that may execute this primed state, we applied PROGENy pathway inference alongside DoRothEA TF activity inference to DESeq2 results from the same contrast. DoRothEA analysis supported the PROGENy findings, with FDR-significant increases in inferred activity of HIF-1α, ZNF384, MYC, and reduced THAP11 (all p_adj_<0.05; Figure 9B), and nominal increases in ATF6, BACH1, BACH2, CEBPG, E2F1, E2F4, HSF1, MEF2A, NFKB2, SP1, THAP1, ZBTB11, ZNF263, and ZNF740 (all unadjusted p<0.05, Table S11).

Integration of DoRothEA with GO-BP leading-edge modules linked HIF1A and MYC activity, with support from E2F1 and E2F4, to metabolic and bioenergetic programs involved in increased nutrient-responsive transcription, biosynthetic demand, and mitochondrial remodeling. In parallel, inferred activity of HSF1, ATF6, CREB3, and trend-level ATF4 supported the UPR/ER-stress response module, aligning with increased expression of chaperone, ER protein-handling, and protein quality-control genes. Furthermore, DTG treatment enhanced candidate activation and immune regulation activity via MEF2A, CEBPG, SP1, NFKB2, and E2F1/E2F4, with weaker support from the MAPK/AP-1/ETS-associated regulators JUNB and ETV4. Although select NFκB-family genes were upregulated, PROGENy did not detect significant activation of the TNFα or NFκB candidate pathways.

Since DTG may modify the response to TNFα-induced HIV expression, we also explored changes in transcriptional signatures among the latently infected cell lines. In the presence of TNFα stimulation, cells pretreated with DTG showed enhanced classical HLA-I transcript induction, with significant enrichment of HLA-A/B/C in J-Lat and HLA-A/C in C-Lat cells (all p_adj_<0.01; Data S5). In the setting of DTG treatment without external stimuli, C-Lat transcriptional signatures showed a significant decrease in canonical Wnt/β-catenin gene LEF1 (p_adj_<0.001) alongside nominal decreases in LRP5 and TCF7 (unadjusted p<0.05). In addition, a nominal decrease in TCF7 (p<0.01), an increase in GSK3B (p<0.05), and a trend toward increased WNT5A (p=0.09) were observed in J-Lat cells, with the latter two implicated in non-canonical Ca^2+^-dependent WNT activity (Table S9). Finally, among the uninfected primary CD4+ T cells, there were nominal increases in APC (p<0.01) and GSK3B (p<0.05). However, since the WNT/β-catenin PROGENy footprint was not strongly supported by canonical TCF/LEF DoRothEA activity or by a clear WNT-focused GO-BP module, it is interpreted as a secondary pathway-level footprint (Figure S6). Thus, the candidate PI3K and MAPK transcriptional footprints represent the most strongly supported PROGENy links to the observed GSEA/leading-edge modules, while TGFβ and WNT provide secondary support that DTG alters broader cell-state regulatory pathways.

## DISCUSSION

As shown previously, there was a significant, transient increase in ex vivo HIV outgrowth following a switch to DTG-based ART in this cohort of Ugandan PWH^22^. This increase may represent an increase in overall reservoir size, or an increase in the ease with which cells are reactivated ex vivo. The present study provides in vivo, ex vivo, and in vitro data demonstrating that DTG exposure is associated with host-cell remodeling toward a metabolically primed, stress-adapted, activation-competent state. These data suggest that switching from a non-INSTI to DTG-based ART transiently shifts CD4+ T cells, including reservoir-harboring cells, to a state with a lower threshold for induced HIV transcription.

The current study supports this hypothesis at several levels. First, the switch to DTG was associated with broad remodeling of circulating plasma immune markers of T cell activation, inflammatory signaling, cytotoxic effector activity, immune regulation, and checkpoint-associated pathways in vivo. These changes did not reflect uniform, nonspecific inflammation; instead, the post-DTG state was defined by coordinated immune, vascular/platelet, altered Wnt/bone, and tissue-remodeling biology. The rapid increase (0-1-year post-DTG) in IL-2Rα, IFNγ, TNFα, IL-17, and IL-12, alongside modulatory or inhibitory signals like IL-10, CTLA4, and soluble PD-1 and TIM-3, suggests an acute burst of activation-associated changes at DTG initiation, accompanied by a counter-regulatory response. Furthermore, the delayed TGFβ1 response may reflect immune remodeling or compensatory regulatory processes following the heightened activation-associated state and coincided with a delayed increase in IL-2.

Granzyme B and perforin are canonical cytotoxic mediators released primarily by cytotoxic T lymphocytes (CTLs) and NK cells, which act in concert to induce target-cell killing^35,36^. In addition to the proposed early phase of heightened T cell activation, supported by the release of TNFα and IFNγ, increased Granzyme B and Perforin, together with an increase in the relative abundance of cytotoxic CD56^dim^ NK cells, suggest enhanced cytotoxic effector activity^37–40^. These changes coincided with an acute decrease in soluble Bcl-2, suggesting transient perturbation of apoptosis/survival-associated biology during the same window in which reservoir inducibility increased^41^. Notably, the acute plasma decreases in sCD40L, RANTES/CCL5, and IL-8/CXCL8 observed in vivo were not mirrored by significant decreases in *CD40LG*, *CCL5*, or *CXCL8* transcripts in primary CD4+ T cells treated with DTG in vitro. Because plasma measurements cannot identify cellular sources or tissue redistribution, the lower levels of circulating mediators may reflect systemic remodeling of the chemokine/platelet axis, altered release, receptor binding, compartmentalization, or non-CD4+ cellular sources, rather than direct suppression of these genes in CD4+ T cells^42–44^.

In vivo, the significant reductions in naïve CD4 and CD8 T cells, with a concomitant increase in cytotoxic effector CD56^dim^ NK cells, between pre-DTG and 0-1-year post-switch timepoints could suggest DTG-mediated enhanced immune surveillance. Importantly, the global reductions in PD-1- and TIM-3-expressing CD4+ and CD8+ T cell populations following αCD3/CD28 stimulation among cells obtained 0-1-year post-DTG suggest that the early post-DTG period is associated with altered expression of checkpoint and T cell states. The increased cell-surface expression of activation- and effector-function-associated markers after polyclonal stimulation suggests a more responsive reservoir phenotype due to changes in activation potential rather than basal immune activation alone. This is directly relevant to the LVR because its inducibility is strongly influenced by the host cell’s ability to respond to activating stimuli^45–47^.

The most direct evidence of DTG-induced priming came from the in vitro cellular latency experiments. DTG pretreatment did not act as an acute latency-reversing agent alone; rather, it enhanced the response of latently infected cells to subsequent TNFα stimulation. Because EFV did not reproduce this effect under matched conditions, this argues against a nonspecific consequence of ARV exposure, namely, inducing cell stress and subsequent activation. DTG increased inducible HIV transcription across two independent latency cell models, providing controlled, experimental evidence that DTG can increase inducibility without requiring new infection, viral replication, or reservoir expansion. Consistent with this priming model, the 78% of Hallmark gene sets that were directionally retained following TNFα stimulation indicate that TNFα stimulation modified, but did not eliminate, DTG-associated transcriptional modifications.

Previous studies have shown that plasma levels of TNFα and IFNγ during acute infection strongly correlate with the temporal evolution of viremia in PWH ^48,49^. This trend is thought to result from a positive feedback loop in which TNFα and IFNγ synergistically induce HIV-1 activity in infected responder cells^48,50^. While participants in the Rakai LVR cohort remained virally suppressed post-DTG and there was no evidence of viral evolution in the viral reservoir^22^, the significant increases in markers of T cell activation observed in vivo and demonstrated in vitro, alongside the increased markers of in vivo cytotoxic activity, lead us to postulate that the switch to DTG could potentially enhance targeting of HIV reservoir cells, accelerating their elimination. In fact, a recent study investigating the effects of DTG intensification on the LVR found a significant reduction of intact proviruses in the group receiving double the standard DTG dose compared to those receiving the standard dose^51^. In contrast to the data presented here, flow cytometric analysis of the DTG intensification group showed a reduction in activation markers, including CD38+/HLA-DR+ CD8 T cells, and exhaustion markers showed mixed trends with decreased TIGIT+, but increased PD-1+ CD4 T cells^51^. However, in contrast to our sex-balanced Ugandan cohort on non-INSTI ART regimens prior to the DTG switch, participants in the intensification study were predominantly male (95%) and Caucasian (85%), were on DTG-based regimens prior to the study start, and follow-up was limited to 84 days^51^.

In non-TNF-α-stimulated cells, DTG exposure was associated with immune- and metabolic-associated transcriptional remodeling including the increased expression of glycolysis-associated genes and an inferred increase in PI3K/MAPK pathway and MYC/HIF1A TF activity. Consistent with previous evidence that PI3K/Akt and ERK/MAPK signaling support activation-induced glucose uptake and glycolysis in T cells, our findings suggest that this increased inferred activity in DTG-treated, unstimulated cells may reflect metabolic remodeling supporting enhanced glucose utilization upon subsequent stimulation.^52^ In this context, the absence of increased GFP induction by DTG alone in the latency reporter cell lines but enhanced GFP response to TNFα after DTG pretreatment is consistent with DTG-associated metabolic remodeling supporting increased cellular responsiveness to inflammatory stimulation rather than direct induction of HIV expression.^52–58^ However, pathway and TF activity are inferred from transcriptomic data, and a causal role of these pathways and their contribution to DTG-associated CD4+ T cell priming remain to be tested directly. Finally, although both DTG and EFV induced UPR/ER-stress-associated changes, EFV did not reproduce the enhanced HIV reactivation observed with DTG, suggesting that cell stress alone is insufficient to explain the DTG-induced priming phenotype.

Despite the benefits of DTG-based regimens, there have been some adverse clinical side effects reported upon switching from non-INSTI to INSTI-based therapy, including reports of weight gain, increased risk of diabetes mellitus, and increased risk of cardiovascular disease^59–69^. While previous studies examining the clinical findings associated with INSTI-based ART regimens have reported mixed results, increased weight gain and/or body mass index with DTG or INSTI use appear most prominent among female PWH and cohorts of African or ethnically black participants^14,15,63,67–71^. These findings are often observed within the first year or two after initiation or switch to a DTG-containing regimen, aligning closely with the temporal patterns in this study.

For example, in the RESPOND cohort, INSTI use was associated with increased incidence of cardiovascular disease shortly after initiation, which normalized to that of non-INSTI-exposed participants after two years, and a retrospective analysis of United States insurance claims observed an increased incidence of cardiometabolic events among INSTI users (compared to non-INSTI users)^61,64^. In this African, predominantly female cohort, we observed a largely temporary coordinated pattern of soluble immune, inflammatory, vascular/platelet, Wnt/bone-associated, and survival/apoptosis-related changes that may provide temporal biological context for these clinical observations^61,64,68,69^.

We observed an early in vivo decrease in Bcl-2 and DKK1, together with the sustained increase in Sclerostin and the delayed elevation of TGFβ1. Bcl-2 is classically associated with cell survival and resistance to apoptosis, while DKK1 and Sclerostin have a role in bone and tissue remodeling and are negative regulators of Wnt/β-catenin signaling^41,72–74^. Produced primarily by osteocytes, Sclerostin is a potent inhibitor of canonical Wnt/β-catenin signaling, with DKK1 being a direct transcriptional target of this pathway^73–75^. Our findings are consistent with DTG-enhanced Sclerostin production leading to inhibition of Wnt/β-catenin signaling and a transient decline in plasma DKK1^74^. This interpretation is supported by the transcriptional data from HIV-infected cell lines and uninfected CD4+ cells exposed to DTG ex vivo, which showed significant decreases in canonical WNT-associated genes, enrichment of non-canonical WNT biological processes, and inferred pathway and transcription factor activity. However, future studies will be needed to determine whether DTG directly shifts the balance between canonical and non-canonical WNT pathways and to establish its broader physiological consequences^76–78^. Furthermore, DTG’s priming effects should be considered in experiments that use it, or other INSTIs, to prevent secondary infections when testing the efficacy of LRAs.

Together, our findings reveal an immunomodulatory role for DTG beyond its canonical antiviral activity, characterized by temporal remodeling of the host immune milieu and priming of latently infected cells for inflammatory stimulation. Whether enhanced HIV inducibility following DTG exposure translates into increased immune recognition and clearance of reservoir-harboring cells remains an important question, particularly in the context of shock-and-kill cure strategies. Our findings provide a rationale for investigating whether the strategic initiation or intensification of DTG can enhance the activity of latency-reversing agents and thereby facilitate immune-mediated reservoir clearance. More broadly, the capacity of DTG to modulate T-cell responsiveness raises the possibility of harnessing its immunomodulatory properties in settings of impaired cellular immunity or as an adjunct to T cell-based immunotherapies. Elucidating the exact molecular mechanisms underlying DTG-mediated immune modulation and cell priming will be critical to determining its therapeutic potential in future HIV cure strategies and other immunotherapeutic strategies.

## Limitations of the study

There are several limitations associated with this study. Due to limited cell viability after ex vivo stimulation, some samples were removed from the flow cytometry analysis. Additionally, the in vitro work was conducted using immortalized HIV-infected cell lines, and while the RNA-seq experiments were extended to uninfected primary cells, only a small number of donors were used (n=3), which may limit generalizability. Additionally, these RNAseq experiments were conducted exclusively in T cells, and therefore the relevance of these findings to other tissues and systemic clinical outcomes remains uncertain.

Further work is needed to assess if there are any causal links between the DTG-associated gene sets observed in the RNA-seq analysis and the increased ex vivo HIV outgrowth observed in our cohort and in the cell line models of latency. QVOA assays examined only up to two years post-DTG switch, and long-term follow-up studies are ongoing to examine if any effects on the viral reservoir are lasting. Additionally, some transcriptional responses in C-Lat and J-Lat cells diverged from HIV-negative primary cells. These results should be interpreted cautiously, as the latency models used are derived from highly transformed CEM- and Jurkat-parent cell lines with substantially altered proliferative, metabolic, and signaling states. Additional studies of HIV-infected primary cells or people initiating INSTI-based pre-exposure prophylaxis are warranted to confirm the findings of this study.

Furthermore, it is important to note that this in vivo work was performed in a Ugandan cohort of PWH who were primarily treated during chronic infection and have a wide range of ages and time on ART. This contrasts with many LVR cohorts to date, which are often in the Global North and comprised predominantly of males living with HIV subtype B, or examine individuals treated early in infection. The Rakai LVR Cohort contributes important diversity to our knowledge of HIV persistence, but it remains unknown if the DTG-specific effects are generalizable to other PWH.

Lastly, we want to emphasize that DTG is a highly effective, well-studied component of global ART regimens and has been proven to be incredibly safe worldwide. Our findings should not be interpreted to signify that DTG is unsafe. To the contrary, DTG might serve as a priming agent for cure modalities that require latency reversal, potentially finding an additional use for it as part of HIV cure strategies.

## RESOURCE AVAILABILITY

### Lead contact

Requests for further information and resources should be directed to the lead contacts, Andrew D. Redd and Jessica L. Prodger.

### Materials availability

This study did not generate any new reagents or materials.

### Data and code availability

Applicable code used for data analysis has been deposited on GitHub and is publicly available under the prodgerlab repository "DTG_Paper."

Any additional information required to reanalyze the data reported in this paper is available from the lead contacts upon request and appropriate ethics approval.

## ACKNOWLEDGEMENTS

Sequencing and initial data analysis were conducted at the Frederick National Laboratory for Cancer Research (FNLCR) at the Frederick Sequencing and Genomics Core (FSGC), NCI, NIH, Frederick, MD 21701. We thank the staff of the Imaging Pathogens for Knowledge Translation (ImPaKT) Facility for use of their facility for the in vitro experiments. We also thank David Carter from Robarts Research Institute for evaluating RNA quality control using the Agilent TapeStation system. Finally, we thank all study participants and the Rakai team for their valuable contributions to this study.

This work was supported in part by the Canada Research Chairs Program (CRC-2020-00175, JLP), the Canada Foundation for Innovation (CFI 42343, JLP), National Institutes of Health (NIH) REACH Martin Delaney Collaboratory (UM1AI164565), the Canada Institutes of Health Research (CIHR) Canada Graduate Scholarship Doctoral Award (176586, SNG), the Gilead HIV Cure Grants Program (90072171), and CIHR Project Grants (PJT-155990, AFYP and PJT-162123, MAB).

This research was supported in part by the Intramural Research Program of the National Institutes of Health (NIH). The contributions of the NIH authors were made as part of their official duties as NIH federal employees, are in compliance with agency policy requirements, and are considered Works of the United States Government. However, the findings and conclusions presented in this paper are those of the authors and do not necessarily reflect the views of the NIH or the U.S. Department of Health and Human Services. The funders had no role in study design, data collection and analysis, decision to publish, or preparation of the manuscript.

## AUTHOR CONTRIBUTIONS

Conceptualization: SNG, JNH, RMG, SJR, JLP, ADR; Data Curation: SNG, JNH, IS, AA; Formal Analysis: SNG, JNH, JRV, ET, AP, JLP, ADR; Funding Acquisition: SJR, JLP, ADR; Investigation: SNG, JNH, IS, NA, JD, FH, TK, ST, ET, JLP, ADR; Methodology: SNG, JNH, AP, JLP, ADR; Project Administration: EK, RMG, SJR, JLP, ADR; Resources: AA, TK, ST, EK, MAB, RMG, SJR, ADR; Software: SNG, JRV, AA, AP; Supervision: ET, RMG, SJR, JLP, ADR; Validation: SNG, JRV, ET, AP, JLP, ADR; Visualization: SNG, JNH, AP; Writing – original draft: SNG, JNH, JLP, ADR; Writing – review & editing: all authors.

## DECLARATION OF INTERESTS

The authors declare no competing interests.

## DECLARATION OF GENERATIVE AI AND AI-ASSISTED TECHNOLOGIES IN THE MANUSCRIPT PREPARATION PROCESS

During the manuscript preparation, the authors used ChatGPT to brainstorm and troubleshoot data analysis conducted in R. The authors reviewed, edited, and verified all content and take full responsibility for the content of this published article.

## STAR★METHODS

### Experimental model and study participant details

#### Study participants

Details of this cohort have been previously described^33,79^. Briefly, people with HIV from the Rakai and Kyotera Districts of Uganda who were virally suppressed (viral load < 40 copies/mL) for at least 18 months were recruited for biennial blood draws (∼180 mL) to examine the size and composition of their LVR. The first group of participants were enrolled in 2015 (n=70), and an additional group of participants with known seroconversion dates (n=20) were later enrolled in 2016. At each visit, peripheral blood mononuclear cells (PBMCs) and plasma were isolated and stored. Participant demographics, clinical observations, viral loads, and CD4+ T cell counts were collected at each visit. One participant was excluded from the analysis due to loss of viral suppression during the study, which was attributed to ART interruption during incarceration.

For longitudinal analysis of in vivo cytokines, individuals in the cohort who switched to DTG and maintained it were included (n=75). All available plasma samples were tested. For more intensive flow cytometry cellular analyses, 24 individuals who switched to DTG were selected. Of these participants, 13 were previously shown to have a significant increase in QVOA-measured IUPM at 0-1-year post-DTG switch^22^. The remaining 11 individuals had IUPMs that were not significantly lower and were therefore selected as controls.

Characteristics of this cohort are detailed in Table 1. All participants provided written informed consent, and ethical approval for sample collection and/or data analysis was obtained from the Institutional Review Boards at the National Institutes of Allergy and Infectious Diseases (14IN123), Uganda Virus Research Institute (GC/127/461), Uganda National Council for Science and Technology (HS1651), Johns Hopkins University (CR00044266), and Western University (124581).

HIV-negative participants (n=3) were recruited from Western University, Canada. Prior written informed consent was obtained from all blood donors, and blood was drawn by an experienced, certified phlebotomist. Two participants self-identified as female, and one as male. Ethical approval was obtained from the Research Ethics Board at Western University (127077).

#### Human HIV-infected T cell lines

J-Lat Full Length Cells (clone 10.6) were obtained from BEI Resources (contributed by Dr. Eric Verdin)^34^. The J-Lat 10.6 cell clone consists of Jurkat parent cells obtained from a 14-year-old Caucasian male with childhood T cell acute lymphoblastic leukemia and latently infected with HIV-1 strain R7/E-/GFP, integrated into the SEC16A 2nd intron of the human genome^80,81^.

CEM-A*02 (C-Lat) T cell clones latently infected with defective NL4.3 HIV-1 were generously donated by the Laboratory of Mark Brockman (Simon Fraser University, Canada). The C-Lat cell clone consists of CEM parent cells obtained from a 3-year-11-month-old Caucasian female with childhood T cell acute lymphoblastic leukemia. Both J-Lat 10.6 and C-Lat cell lines contain an integrated HIV provirus that is defective, and therefore non-infectious, due to a frameshift mutation in *env*.

### Method details

#### CD4+ T cell isolation

PBMCs were isolated from freshly obtained whole blood of HIV-negative donors (n=3) using Lymphoprep (STEMCELL) density gradient separation following the manufacturer’s instructions. CD4+ T cells were isolated from PBMCs using the MACS depletion human CD4+ T Cell Isolation Kit (Miltenyi Biotec).

#### Meso-Scale Discovery assays

##### Data Acquisition

Cryopreserved banked plasma samples were thawed, and soluble immune mediators were quantified using the Meso Scale Discovery (MSD) U-Plex and R-Plex electrochemiluminescence assay platform (Meso Scale Diagnostics), according to the manufacturer’s instructions. Mediators were detected using the MESO QuickPlex SQ 120MM system with Methodical Mind software version 2.0.8.

#### Immunophenotyping by flow cytometry

##### Data Acquisition

Cryopreserved banked PBMCs collected pre-DTG, 0-1-year post-DTG, and >1-year post-DTG for 24 participants were thawed in RPMI 1640, Glutamax (Gibco) + 10% FBS (Sigma Millipore) with 1:200 DNase (Stemcell Technologies) and resuspended at 10x10^6^ cells/mL 1x10^6^ cells (100 μL) and plated per sample in a 96-well plate before being washed with 200 μL PBS. Wells were resuspended in 50 μL of Zombie NIR live/dead stain (BioLegend) for 15 minutes at room temperature in the dark. Cells were washed with PBS, resuspended in 50 μL of surface staining antibody master mix (Key Resources Table and Table S3), and incubated for 20 minutes at room temperature in the dark. Cells were washed with PBS before resuspension in 50 μL FoxP3 fix/perm buffer (eBioscience) and incubated for 20 minutes at room temperature in the dark. All wells were washed with 1x fix/perm wash buffer before resuspension in intracellular (ICS) antibody master mix (Key Resources Table and Table S3) prepared in fix/perm wash buffer. Cells were incubated with the antibodies for 20 minutes at room temperature in the dark before washing with fix/perm wash buffer. Wells were resuspended in 150 µL of 1% PFA (Thermo Scientific) in PBS and stored at 4 °C before running flow cytometry.

Samples were run on a 4-laser (16UV-16V-15B-8R) Cytek Biosciences Aurora spectral flow cytometer; data were collected using SpectroFlo v4.0.3 (Cytek Biosciences) and analysed using QMIQ (Dotmatics). The manual gating strategy is presented in Figure S7.

#### Flow cytometry after polyclonal activation

##### Data Acquisition

PBMCs were thawed as described above. After a 3-hour rest, cells were spun down, resuspended at 5x10^6^ cells/mL in RPMI + 10% FBS (as above), and 200 μL were plated for each sample in a 96-well plate. Brefeldin A (10ug/mL, BioLegend) was added to each well, and 5 µL of αCD3/CD28 Dynabeads were added to each stimulated condition well. Plates were incubated at 37°C, 5% CO_2_, overnight. The next morning, the plates were spun down, and all wells were washed with 200 µL PBS. Cells were resuspended in 50 μL Zombie NIR live/dead stain (BioLegend) in PBS and incubated for 10 minutes at room temperature in the dark. Cells were washed with PBS before being resuspended in 50 μL of surface staining antibody master mix (Key Resources Table and Table S5) and incubated for 20 minutes at room temperature in the dark. Cells were washed with PBS before resuspension in 50 µL FoxP3 fix/perm buffer (eBioscience) and incubated for 20 minutes at room temperature in the dark. All wells were washed with 1x fix/perm wash buffer before resuspension in ICS antibody master mix (Key Resources Table and Table S5) prepared in fix/perm wash buffer. Cells were incubated with the antibodies for 20 minutes at room temperature in the dark before washing with fix/perm wash buffer. Wells were resuspended in 150 µL of 1% PFA in PBS and stored at 4 °C before running flow cytometry.

Data were acquired on a Cytek Aurora 4-laser UV spectral flow cytometer using SpectroFlo (Cytek Biosciences). The gating strategy is shown in Figure S8. Samples with <500 live, CD3+ events were excluded from analysis (n=10). Data were analyzed using OMIQ (Dotmatics), and exported data were analyzed using R.

#### Cell culture and stimulation assay

Cells were cultured in Roswell Park Memorial Institute (RPMI, Gibco) 1640 medium supplemented with glutamine, HEPES, Phenol Red, 10% Fetal Bovine Serum (FBS), and 1X penicillin-streptomycin (R10), and maintained at 37°C in a 5% CO_2_-humidified incubator.

C-Lat and J-Lat cells were cultured at a density of 0.5 × 10^6^ cells/mL in 24-well plates at 0.5 × 10^6^ cells/well. Primary CD4+ T cells were cultured at a density of 10^6^ cells/mL in 48-well plates at 0.5 × 10^6^ cells/well. Cells were treated with DTG or EFV (4 μg/mL), or left untreated (vehicle), and placed in a 5% CO_2_ incubator at 37°C. After 22-24 hours, cells were spun at 200 × g for 4 minutes at room temperature, with slow deceleration (4). Supernatant was removed, and cells were resuspended in R10 at a final volume of 1 mL and either stimulated with TNFα (final concentration of 0.1 or 0.3 ng/mL), treated with vehicle control (DMSO), or left untreated for 22-24 hours in a 5% CO_2_ incubator at 37°C. After stimulation, cells were washed with 200 μL 1X PBS (200 × g for 4 min, RT, deceleration 4) and aliquoted for RNA-seq or flow cytometry; half of the C-Lat and J-Lat cells and one-fourth of the primary cells were used for flow cytometry to evaluate cell viability and HIV LTR-driven GFP expression. Cells kept for downstream RNA-seq were stored at -80°C in a minimum of 300 μL of RNAlater prior to RNA extraction (Qiagen).

#### Flow cytometry of LTR-driven HIV-1 transcriptional activity

##### Flow cytometry

Cells were suspended in 200 μL of 1X PBS, washed, and stained with LIVE/DEAD Fixable Red Dead Cell Stain Kit (Invitrogen) for 20 min at room temperature in the dark. Cells were then fixed in 100 μL of 1% paraformaldehyde (Polysciences) for 20 min at room temperature, washed with FACS buffer (consisting of 3% FBS and 5 mM EDTA in 1X PBS), centrifuged at 200 × g for 4 min, and resuspended in 200 μL FACS buffer.

Data were obtained using a Cytek Northern Lights flow cytometer and SpectroFlo (Cytek Biosciences) and exported to R for analysis. Representative manual gating strategies are provided in Figure S9.

#### RNA-sequencing

##### RNA extraction

Total RNA was extracted from cell pellets using the RNeasy Mini Kit in combination with QIAshredder columns and the RNase-Free DNase Set on the QIAcube Connect automated platform (all Qiagen). Briefly, cells were lysed in Buffer RLT containing β-mercaptoethanol (Bio-Rad), vortexed, loaded onto the QIAcube Connect, and processed using the automated RNeasy Mini protocol, including homogenization using QIAshredder columns and on-column DNase digestion to reduce genomic DNA contamination, according to the manufacturer’s instructions, and eluted in 30 μL of RNase-free water (Qiagen). RNA concentration and purity were assessed using a NanoDrop 2000 (Thermo Scientific), and integrity was assessed using Standard and High-Sensitivity RNA ScreenTape kits and an Agilent 4150 TapeStation (Agilent Technologies), according to the manufacturer’s recommendations. RNA was stored at -80°C until sequencing.

##### mRNA Sequencing

RNA-seq was performed at the National Cancer Institute (NCI; Frederick National Laboratory for Cancer Research, NIH). After a quality check (RIN > 7.5), RNA was input at 25 ng, and samples with less than 25 ng of RNA were input at maximal concentration (n=6/54 samples, 11%).

mRNA sequencing libraries were prepared using the Illumina Stranded mRNA Prep and Ligation kit. Libraries were pooled and sequenced on a NovaSeq X Plus 1.5B flow cell with paired-end sequencing (2x151 bp). Samples generated 56-109 million pass-filter reads, with more than 95% of bases above Q30. Sequencing adapters and low-quality bases were trimmed using Cutadapt (v1.18). Trimmed reads were mapped to the human reference genome (GRCh38) and Gencode v30 transcript annotation using STAR (v2.7.0f) with the two-pass alignment option. Library complexity was assessed based on the number of unique fragments among the mapped reads using Picard MarkDuplicate. Gene- and transcript-level expression quantification was performed for all samples using RSEM (v1.3.1).

### Quantification and statistical analysis

#### Data analysis

Data and statistical analyses were conducted in R (v4.6.0; R Foundation for Statistical Computing) unless otherwise stated. Data processing and reshaping were conducted using dplyr, tidyr, and reshape2. Linear mixed-effects models were fit using lme4 and lmerTest, with model selection based on the Akaike information criterion (AIC) performed using MuMIn. Model estimates and 95% confidence intervals were extracted using broom.mixed, and p-values were adjusted for multiple comparisons using the Benjamini–Hochberg method. Figures were generated using ggplot2. A full list of R packages and versions is provided in Table S8.

#### In vivo soluble immune mediators

Longitudinal changes in 38 soluble immune markers were analyzed using linear mixed-effects models, implemented using lmer from the R package lme4, across 7 years of follow-up for the n=75 participants who switched to DTG (n=393 observations)^82^. The participant-level random effect was retained in all models to account for repeated measurements. For each marker, an initial model included DTG status (factor variable with three levels: pre-DTG, 0-1-year post-DTG, >1-year post-DTG), age (continuous), biological sex (factor variable with two levels: male, female), and years on ART (continuous, with 0 years corresponding to ART initiation) as candidate fixed effects. Candidate fixed effects for each analyte were compared using AIC with models fit first using maximum likelihood (REML=FALSE), and the lowest-AIC model was subsequently refit using restricted maximum likelihood (REML=TRUE) for estimation of fixed effects^83^.

#### In vivo PBMC phenotyping

We calculated the counts of cells expressing each marker of interest as a proportion of the appropriate parent population prior to modelling. We imputed values of 0 as halfway between 0 and the lowest recorded value for that analyte. Population frequencies were log_10_-transformed prior to statistical analysis. AIC-guided model selection and linear mixed-effects modelling were performed to identify changes in cellular phenotypes at 0-1-year post-DTG and >1-year post-DTG relative to those samples collected pre-DTG. Candidate fixed-effects included DTG status (factor variable with three levels: pre-DTG, 0-1-year post-DTG, >1-year post-DTG), QVOA response group (categorical variable: participants who experienced a significant increase in QVOA-associated IUPM following the DTG switch [responders; Sig.] and those who did not [controls; Ctrl]), the interaction between DTG status and QVOA response group, age (continuous), biological sex (factor), and years on ART (continuous with ART initiation as 0), with unique participant included as a random effect to account for repeated sampling. For each cellular phenotype, all candidate fixed-effect subsets were compared using AIC with models fitted by a maximum likelihood method, and the lowest-AIC model was subsequently refit using a restricted maximum likelihood for estimation of fixed effects. Model coefficients and 95% confidence intervals were back-transformed from the log_10_ scale and reported as fold-changes. P-values for multiple comparisons were adjusted using the Benjamini-Hochberg false discovery rate procedure, with p_adj_<0.05 considered statistically significant.

#### In vitro stimulation assays

Basal and TNFα-induced GFP expression were analyzed separately. For unstimulated conditions, mean GFP positivity was analyzed using a linear mixed-effects model with pretreatment (EFV or DTG), cell type (C-Lat or J-Lat 10.6), and their interaction as fixed effects, experiment as a random intercept (representing biological replicates), and vehicle-treated cells (DMSO) as the reference condition. For stimulated conditions, TNFα-induced GFP expression was first calculated within each biological replicate and pretreatment condition by subtracting the corresponding unstimulated GFP value from the GFP value following TNFα stimulation. These TNFα-induced responses were then analyzed using a linear mixed-effects model with pretreatment (EFV or DTG), TNFα concentration (0.1 or 0.3 ng/mL), cell type (C-Lat or J-Lat 10.6), and their interactions as fixed effects, with experiment included as a random intercept. Models were fit using restricted maximum likelihood (REML=TRUE). Estimated marginal means were obtained using emmeans, and planned contrasts compared DTG and EFV with the respective no-pretreatment/vehicle reference within each cell type and stimulation condition^84^. Degrees of freedom were estimated using the Kenward–Roger method, and p-values were adjusted within each stratum using Benjamini–Hochberg false-discovery rate correction.

#### mRNA sequencing data analysis

Technical replicates from each of the three biological replicates detailed above were pooled for C-Lat, J-Lat 10.6 cells, or uninfected primary CD4+ T cells. RNA-seq count data were analyzed separately for each cell type and rounded to the nearest integer prior to differential-expression analysis. We encoded treatment-stimulation conditions as a categorical variable with the following levels: vehicle, TNF, DTG, DTG+TNF, EFV, and EFV+TNF. Lowly expressed genes were removed separately within each cell type by retaining genes with at least 10 counts in all biological replicates from at least one experimental condition.

#### Differentially expressed gene analysis

Differentially expressed genes (DEGs) were identified using DESeq2, with a paired design incorporating donor and biological experiment (∼ Donor + Experiment)^85^. The following contrasts were tested: DTG versus vehicle, EFV versus vehicle, DTG versus EFV, TNFα versus vehicle, DTG+TNFα versus TNFα, EFV+TNFα versus TNFα, DTG+TNFα versus EFV+TNFα, DTG+TNFα versus vehicle, and EFV+TNFα versus vehicle. DEGs were considered statistically significant at a Benjamini-Hochberg-adjusted p-value threshold of p_adj_<0.05. DESeq2 genes for each cell type and contrast were visualized using volcano plots of log_2_ fold-change versus −log_10_ FDR-adjusted p-value. Genes with FDR-adjusted p-values <0.05 were considered significantly upregulated or downregulated based on the direction of their log_2_ fold-change, with positive indicating higher expression in the treatment group and negative in the reference group.

Gene set enrichment analysis (GSEA; clusterProfiler) was performed separately for each cell type and contrast using genes ranked by the DESeq2 Wald statistic to incorporate both the magnitude and uncertainty of differential expression while retaining the direction of the treatment effect^86^. If multiple Ensembl identifiers mapped to the same gene symbol, the entry with the greatest absolute Wald statistic was retained. Genes were ranked from the most positive to the most negative Wald statistic, with positive normalized enrichment scores (NES) indicating enrichment in the comparison group and negative NES indicating enrichment in the reference group.

Hallmark gene sets were retrieved using the human Molecular Signatures Database (MSigDB) Hallmark collection via msigdbr^87^. Gene Ontology Biological Process (GO-BP) enrichment analysis was performed using gseGO from clusterProfiler^86^. For GO-BP analyses, gene symbols were converted to Entrez identifiers, and when multiple gene symbols were mapped to the same Entrez identifier, the entry with the greatest absolute Wald statistic was retained. Gene sets containing 10-500 genes were tested, and enrichment p-values were adjusted for multiple comparisons using the Benjamini-Hochberg FDR adjustment procedure.

For subsequent gene-level interpretation of enriched biological processes, leading-edge genes contributing to GSEA pathway enrichment were identified and examined alongside their corresponding DESeq log_2_ fold-changes, Wald statistics, and adjusted p-values, thereby retaining gene-level differential-expression evidence separately from pathway-level enrichment. For visualization, significant GO-BP terms (p_adj_<0.05) were restricted using prespecified keywords representing biological processes relevant to immune activation and inflammatory responsiveness (Table S9). Eligible pathways were grouped into the following biological themes: T cell activation/differentiation, cytokine/inflammatory signaling, innate/antiviral immune response, antigen processing/presentation, cell migration/adhesion, metabolic/mitochondrial processes, lipid/cholesterol metabolism, UPR/ER protein handling, or other cellular processes. Because GO terms are highly redundant, representative terms were selected separately within each biological theme and enrichment direction. Candidate pathways were prioritized by lowest pathway FDR, followed by absolute NES and leading-edge gene count. To reduce redundancy, terms belonging to the same normalized pathway family or exhibiting a Jaccard overlap of ≥0.70 among leading-edge genes were considered redundant, after which remaining terms were further reduced using Wang semantic similarity implemented in GOSemSim with a threshold of 0.75^88^.

The 30 remaining non-redundant terms with the greatest absolute NES were displayed. Pathway reduction was applied only for visualization purposes; downstream leading-edge gene analyses retained all FDR-significant GO-BP terms meeting the prespecified biological relevance criteria, irrespective of whether or not they were included in the visualization.

To assess whether DTG-associated transcriptional programs were retained following TNFα stimulation, Hallmark NES values from DTG versus vehicle were compared to those from DTG+TNFα versus TNFα. Hallmark terms available in both contrasts were paired, and Pearson correlation was calculated.

#### Pathway and transcription factor activity inference

Pathway activity was inferred using PROGENy implemented in decoupleR, obtaining the top 500 footprints per pathway across the human network^89^. The multivariate linear model method (run_mlm) was used to infer the pathway enrichment scores, with a minimum regulon size of five genes. Pathways were considered significantly enriched with an FDR-adjusted p<0.05. For descriptive gene-level integration, we classified genes as directionally concordant when the sign of the product of the DESeq2 Wald statistic and PROGENy gene weight matched the sign of the inferred pathway score for FDR-significant PROGENy pathways.

Transcription factor (TF) activity was inferred using the DoRothEA regulons implemented through decoupleR^90^. We retained human TF-target interactions with DoRothEA confidence levels A, B, or C, and estimated activity using multivariate linear modelling with a minimum regulon size of five genes, using the same DESeq2 Wald-statistic matrix employed for PROGENy. DoRothEA p-values were BH-adjusted, and TF activities with p_adj_<0.05 were considered significant. Positive and negative scores indicate increased inferred TF activity in the comparison and reference groups, respectively.

#### HIV RNA-seq read mapping and quantification

Using Linux, raw paired-end RNA-seq reads were quality-filtered and trimmed with Trimmomatic (v0.39), removing Nextera adapters, head cropping (15 bp), sliding window trimming (window size = 4 bp, Phred score ≥ 20), and minimum read length (45 bp)^91^. Paired reads were mapped to the human reference genome (GRCh38) with STAR (v2.7.11b)^92^. Unmapped reads were kept for further viral assembly and downstream analyses.

Human-unmapped paired-end RNA-seq reads were aligned to the corresponding cell-line-specific HIV proviral reference sequence using splice-aware minimap2 (v2.31)^93^. Alignments were sorted and indexed using SAMtools^94^. Properly paired primary alignments were counted as HIV-mapped fragments and normalized to the total number of human-unmapped input fragments, reported as HIV fragments per million human-unmapped fragments (FPMU). HIV FPMU were log10-transformed prior to statistical analysis.

For each cell type, experiment, and pretreatment condition, the TNFα-induced HIV transcription was calculated as the difference in log_10_-transformed HIV FPMU between TNFα-simulated and matched unstimulated samples. These TNFα-induced sample values were then compared across pretreatment conditions to determine whether DTG or EFV pretreatment altered the magnitude of the transcriptional response to TNFα using a linear mixed-effects model, considering pretreatment, cell type, and their interaction as fixed effects, and experiment as a random intercept. Estimated marginal means were calculated within each cell type, and prespecified contrasts compared DTG or EFV versus no pretreatment. P-values were BH-adjusted for multiple comparisons, and model estimates and 95% confidence intervals were back-transformed as fold differences in TNFα-induced HIV transcription.

## KEY RESOURCES TABLE

| REAGENT or RESOURCE | SOURCE | IDENTIFIER |
|---|---|---|
| Antibodies |  |  |
| CD33 | BioLegend | 303417 |
| CD11c | BioLegend | 566135 |
| CD123 | BioLegend | 306012 |
| CD25 | BD Biosciences | 563352 |
| CCR7 | BioLegend | 353234 |
| LOX1 | BioLegend | 358610 |
| KLRG1 | BD Biosciences | 565393 |
| CD38 | BD Biosciences | 563965 |
| CD19 | BioLegend | 363010 |
| CD56 | BioLegend | 362512 |
| HLA-DR | BioLegend | 307672 |
| CD3 | BD Biosciences | 612964 |
| CD4 | BD Biosciences | 612936 |
| CD8 | BD Biosciences | 612754 |
| CD16 | Biolegend | 302046 |
| CD14 | BD Biosciences | 612902 |
| CD86 | BioLegend | 374214 |
| CD45RA | BD Biosciences | 612926 |
| CD15 | BD Biosciences | 563872 |
| CD27 | BioLegend | 302856 |
| PD1 | BD Biosciences | 612991 |
| CD21 | BD Biosciences | 551064 |
| Zombie NIR L/D | BioLegend | 423105 |
| FOXP3 | BioLegend | 320116 |
| Ki67 | Abcam | 350526 |
| CPT1a | Abcam | Ab171449 |
| HK2 | Abcam | Ab228819 |
| Tomm20 | Abcam | Ab210047 |
| GLUT1 | Abcam | Ab195020 |
| VDAC1 | Abcam | Ab14734 |
| CCR7 | BD Biosciences | 749655 |
| CXCR3 | BD Biosciences | 740603 |
| CD69 | BioLegend | 310938 |
| KLRG1 | BD Biosciences | 565393 |
| CD25 | BD Biosciences | 612918 |
| PD-1 | BD Biosciences | 750260 |
| TIM-3 | BD Biosciences | 748820 |
| CD28 | BD Biosciences | Custom |
| CD127 | BD Biosciences | Custom |
| CD4 | BD Biosciences | 612887 |
| CD45RA | BD Biosciences | 560674 |
| TIGIT | BD Biosciences | Custom |
| OX40 | BD Biosciences | 563664 |
| CD27 | BD Biosciences | 563327 |
| CD8a | BioLegend | 300934 |
| CXCR5 | BD Biosciences | Custom |
| IL21 | BioLegend | 513004 |
| HK2 | Abcam | Ab228819 |
| TCF1 | R&D Systems | IC8224G |
| IL2 | BD Biosciences | 564164 |
| TNF | BD Biosciences | 566359 |
| CPT1a | Abcam | Ab128568 |
| Tomm20 | Abcam | Ab210047 |
| GLUT1 | Abcam | Ab195020 |
| CD3 | BD Biosciences | 612940 |
| IFNg | BD Biosciences | 566394 |
| VDAC1 | Abcam | Ab14734 |
| Biological samples |  |  |
| Healthy donor peripheral blood mononuclear cells (PBMCs) | Western University | REB#127077 |
| Peripheral blood mononuclear cells (PBMCs) from people with HIV | Rakai Health Sciences Program | REB#124581 |
| Plasma from people with HIV | Rakai Health Sciences Program | REB#124581 |
| Chemicals, peptides, and recombinant proteins |  |  |
| RPMI 1640 Medium, HEPES | Gibco | Cat#22400105 |
| Dolutegravir (DTG, S/GSK1349572) | MedChemExpress | Cat#HY-13238 |
| Efavirenz (EFV, DMP 266) | MedChemExpreess | Cat#HY-10572 |
| Human TNFα | Invitrogen | Cat#300-01A-10UG |
| LIVE/DEAD Fixable Red Dead Cell Stain Kit, for 488 nm excitation | Invitrogen | Cat#L23102 |
| Foxp3/ Transcription Factor Staining Buffer Set | eBiosciences | 00-5523-00 |
| Critical commercial assays |  |  |
| U-PLEX | Meso Scale Discovery | Custom |
| R-PLEX | Meso Scale Discovery | Custom |
| SepMate-50 (IVD) | STEMCELL | Cat#85460 |
| Lymphoprep | STEMCELL | Cat#18061 |
| MACS depletion CD4+ T cell Isolation Kit, human | Miltenyi Biotec | Cat#130-096-533 |
| RNeasy Plus Mini Kit | QIAGEN | Cat#74134 |
| Experimental models: Cell lines |  |  |
| J-Lat full-length cells, clone 10.6 (J-Lat 10.6) | Verdin et al.<sup>3</sup>; BEI resources | Cat#ARP-9849; Acc. CVCL_8281 |
| Latent CEM-A*02 T cells (C-Lat) | Mark Brockman, Simon Fraser University | N/A |
| Software and algorithms |  |  |
| R | Posit, PBC | https://posit.co/products/open-source/rstudio |
| RStudio (v2026.4.0.526) | R Core Team | https://www.r-project.org/ |
| SpectroFlo | Cytek Biosciences | https://cytekbio.com/pages/spectro-flo |
| Microsoft Excel | Microsoft Office | https://www.microsoft.com/en-ca/microsoft-365/excel |
| OMIQ | Dotmatics | https://www.dotmatics.com/solutions/omiq |
| MESO QuickPlex SQ 120MM with Methodical Mind software | Meso Scale Diagnostics | https://www.mesoscale.com/en/products_and_services/instrumentation |

## SUPPLEMENTAL INFORMATION

### Supplementary Figures

**Figure S1. Temporal changes in soluble immune markers, related to Figure 1**. DTG-associated changes in soluble immune markers post-switch. Fold-change from pre-DTG levels was calculated from the mixed-effects model fixed-effect estimate (β) of the effect of DTG switch at 0-1-year post-DTG or >1-year post-DTG (n=393 samples across the three time periods from 75 participants). Each point represents an individual analyte measurement plotted as log_10_-transformed concentration (pg/mL) against years relative to the DTG switch. Negative values on the x-axis indicate samples collected before DTG initiation, while positive values indicate samples collected after the DTG switch. The dashed vertical line denotes the DTG switch date (day 0). Points are colored by DTG time period: grey represents pre-DTG, pink represents 0-1-year post-DTG, and purple represents >1-year post-DTG. Solid lines show unadjusted linear trends within each DTG-status period, with shaded regions representing 95% confidence intervals. Statistical comparisons were derived from mixed-effects model estimates with Benjamini–Hochberg adjustment (****p_adj_<0.0001, ***p_adj_<0.001, **p_adj_<0.01, *p_adj_<0.05).

**Figure S2. Immunophenotyping of PBMCs from Rakai LVR cohort participants post-DTG switch, related to Figure 2. (A)** QVOA-associated changes in in vivo immune cell populations. Fold-change from the QVOA control group was calculated from the mixed-effects model fixed-effect estimate (β) of the effect of QVOA responder status. Black diamonds represent significant changes (p_adj_<0.05), and unfilled diamonds represent non-significant changes (p_adj_>0.05). **(B-F)** Temporal participant data for corresponding cell populations (naïve CD4+ T cells of live CD3+ [B], naïve CD8+ T cells of live CD3+ [C], TEMRA CD4+ of live CD4+ T cells [D], CM CD4+ within live CD4+ T cells [E], total NK cells within live PBMC by QVOA group [F]) identified in Figure 2A and (A). The black dashed line represents the mean proportion of the respective cell population over time in the QVOA responder group (individuals in pink), whereas the black solid line represents the mean proportion in the control group (individuals in blue). Statistical comparisons were based on mixed-effects model estimates with or without estimated marginal mean contrasts, as appropriate. All p-values were adjusted for false discovery using the Benjamini–Hochberg procedure (****p_adj_<0.0001, ***p_adj_<0.001, **p_adj_<0.01, *p_adj_<0.05).

**Figure S3. Stimulation-induced ex vivo T cell responses post-DTG switch, related to Figure 3. (A)** QVOA-associated changes in T cell effector function and exhaustion markers post-stimulation. Fold-change from the QVOA control group was calculated from the mixed-effects model fixed-effect estimate (β) of the effect of QVOA responder status. Black diamonds represent significant changes (p_adj_<0.05), and unfilled diamonds represent non-significant changes (p_adj_>0.05). All p-values were adjusted for false discovery using the Benjamini–Hochberg procedure (****p_adj_<0.0001, ***p_adj_<0.001, **p_adj_<0.01, *p_adj_<0.05). **(B)** Temporal frequency of IL-2+ CD8+ T cells within the total live CD3+ population between QVOA controls and responders (n=14). **(C)** Temporal frequency of resting CD4+ T cells within the total live CD3+ population (n=14). Statistical comparisons were based on mixed-effects model estimates with or without estimated marginal mean contrasts, as appropriate.

**Figure S4. DTG selectively primes latent HIV reporter cells for enhanced TNFα-induced reactivation at 0.3 ng/mL TNFα.** C-Lat and J-Lat 10.6 HIV-1 latency reporter cells were cultured in media alone or pretreated with EFV or DTG (4 μg/ml) for 24 h prior to TNFα stimulation (0.3 ng/mL). GFP expression was quantified by flow cytometry 24 h after TNFα stimulation, as a measure of HIV LTR-driven transcriptional reactivation. The TNFα-only condition received no antiretroviral pretreatment for 24 h prior to stimulation. Quantification of TNFα-induced GFP-positive cells following EFV or DTG pretreatment and TNFα stimulation (0.3 ng/mL). Vehicle-treated (DMSO), unstimulated cells served as the reference condition for normalization across all conditions. Points represent independent experiments, with matched experiments represented by point shape. DTG pretreatment significantly increased TNFα-induced GFP expression in both C-Lat and J-Lat 10.6 cells relative to TNFα alone (both p_adj_<0.001), whereas EFV pretreatment did not (p_adj_=0.15 and 0.17 for C-Lat and J-Lat 10.6 cells, respectively). Shapes represent independent biological replicates and colors represent pretreatment condition. Statistical comparisons were derived from mixed-effects model estimated marginal mean contrasts with Benjamini–Hochberg adjustment (****p_adj_<0.0001, ***p_adj_<0.001, **p_adj_<0.01, *p_adj_<0.05).

**Figure S5. DTG pretreatment increases HIV-derived RNA following TNFα stimulation in C-Lat and J-Lat 10.6 latency models.** Log10-transformed normalized HIV fragments per million human-unmapped fragments (FPMU) was calculated for each condition. Left panels show HIV transcript abundance expressed as fold-change relative to matched vehicle, unstimulated conditions. Right panels show relative TNFα induction, calculated as the TNFα-induced fold-change within each pretreatment condition, normalized to the TNFα-induced fold-change without pretreatment. Pretreatment with DTG resulted in a TNFα-induced transcriptional response 2.57-fold greater in C-Lat cells (CI=1.78-3.71, p_adj_<0.001) and 3.71-fold greater in J-Lat 10.6 cells (CI=2.56-5.36, p_adj_<0.001), relative to no pretreatment. In contrast, EFV pretreatment did not significantly alter the TNFα-induced transcriptional response in either cell line (1.27-fold change, CI=0.88-1.84, p=0.113 and 1.21-fold change, CI=0.84-1.75, p=0.197, for C-Lat and J-Lat 10.6 cells, respectively). Shapes represent independent biological replicates and colors represent pretreatment conditions. Statistical comparisons were derived from mixed-effects model estimated marginal mean contrasts with Benjamini–Hochberg adjustment (****p_adj_<0.0001, ***p_adj_<0.001, **p_adj_<0.01, *p_adj_<0.05).

**Figure S6. DTG induces a metabolically primed and stress-adapted baseline state in HIV latency reporter cells. (A-B)** GSEA of GO-BP terms in DTG- versus vehicle-treated cells (C-Lat cells [A] and J-Lat 10.6 cells [B]). Positive normalized enrichment scores (NES) indicate enrichment in DTG-treated cells, whereas negative NES indicate enrichment in vehicle-treated cells. Point size represents leading-edge gene count, and color represents −log_10_ adjusted p-value. All p-value adjustments were performed using the Benjamini-Hochberg (BH) method. **(C-D)** PROGENy pathway activity inference in DTG-treated cells compared to vehicle-treated cells. Pathway activity was inferred from DESeq2 Wald statistics using human PROGENy transcriptional footprints (C-Lat cells [C] and J-Lat 10.6 cells [D]). Positive scores indicate greater inferred activity in the comparison group (DTG), whereas negative scores indicate greater inferred activity in the reference group (vehicle). Bar shading reflects the magnitude of the BH-adjusted p-value, with pink/purple and teal denoting positive and negative activity scores, respectively. **(E-F)** DoRothEA-inferred transcription-factor (TF) activity for DTG versus vehicle treatment (C-Lat cells [E] and J-Lat 10.6 cells [F]). TFs with an unadjusted p<0.05 are displayed; positive and negative scores indicate greater inferred activity following DTG or vehicle treatment, respectively. Bubble shading represents the BH-adjusted p-value (****p_adj_<0.0001, ***p_adj_<0.001, **p_adj_<0.01, *p_adj_<0.05).

**Figure S7. Gating strategy used for broad immunophenotyping analysis of PBMCs from the Rakai LVR cohort, related to Figure 2**. Gating on lymphocytes, single cells, live cells, CD4+ T cell subsets, and NK cells.

**Figure S8. Gating strategy used for T cell activation/exhaustion analysis of stimulated PBMCs from the Rakai LVR cohort, related to Figure 3**. Gating on lymphocytes, single cells, live CD3+ cells, CD4+ and CD8+ T cell subsets, and activation/exhaustion markers within CD4+ and CD8+ subsets.

**Figure S9. Gating strategy used for in vitro HIV latency reporter cell lines. (A)** Gating on live J-Lat or C-Lat cells based on size (FSC-Area) and granularity (SSC-Area). **(B)** Singlet gate (FSC-Height versus FSC-Area). **(C)** Gating on live cells (SSC-Area versus LIVE DEAD Red-Area). **(D)** Gating on GFP+ J-Lat or C-Lat cells (SSC-Area versus GFP-Area).

### Supplementary Tables

**Table S1. AIC results for soluble immune molecules, related to Figure 1**.

**Table S2. Demographic data from the subset of Rakai LVR cohort participants selected for flow cytometry, related to Figures 2 and 3**.

**Table S3. Flow cytometry antibodies for the broad immunophenotyping panel, related to Figure 2**.

**Table S4. AIC results for the broad immunophenotyping of PBMCs, related to Figure 2**.

**Table S5. Flow cytometry antibodies for the T-cell panel, related to Figure 3**.

**Table S6. AIC results for the T-cell panel, related to Figure 3**.

**Table S7. PROGENy signaling pathway activity inference of the DTG versus vehicle contrast in primary CD4+ T cells, related to Figure 6**.

**Table S8. Complete list of all R packages used.**

**Table S9. Prespecified terms for reduced redundancy of GO-BP network categorization terms, related to Figures 5 and 6**.

### Supplementary Data

**Data S1. MEM results for soluble immune molecules, related to Figure 1**.

**Data S2. MEM results for the broad immunophenotyping of peripheral blood mononuclear cells, related to Figure 2**.

**Data S3. MEM results for the T-cell panel, related to Figure 3**.

**Data S4. mRNA-seq libraries summary, related to Figure 5**.

**Data S5. DEG results for all cell types across all contrasts (DESeq2), related to Figures 5 and 6**.

**Data S6. GSEA with GO-BP network categorization for all cell types across all contrasts, related to Figures 5 and 6**.

**Data S7. FDR-significant hypothesis-driven GO-BP for DTG versus vehicle contrast in primary CD4+ T cells, related to Figure 5**.

**Data S8. Leading-edge genes of the DTG versus vehicle contrast in primary CD4+ T cells, related to Figures 5 and 6**.

**Data S9. FDR-significant hypothesis-driven GO-BP for DTG versus EFV contrast in primary CD4+ T cells, related to Figure 6**.

**Data S10. Leading-edge genes of the DTG versus EFV contrast in primary CD4+ T cells, related to Figure 6**.

**Data S11. DoRothEA TF activity inference of the DTG versus vehicle contrast in primary CD4+ T cells, related to Figure 6**.

## Notes

### Competing Interest Statement

The authors have declared no competing interest.

