## Supplemental Tables for "Switching to dolutegravir transiently increases immune activation and HIV-1 latency reversal"

**Table S1. Akaike’s information criterion (AIC) results for soluble immune molecules.**

| Analyte | Selected Fixed Effects | AIC | Formula |
| --- | --- | --- | --- |
| Bcl2 | Age + DTG_status + YrsonART | 664.47 | logvalue ~ Age + DTG_status + YrsonART + (1 \| Sample.ID) |
| CCN1 | DTG_status + Sex + YrsonART | -444.68 | logvalue ~ DTG_status + Sex + YrsonART + (1 \| Sample.ID) |
| CTLA4 | DTG_status | 239.64 | logvalue ~ DTG_status + (1 \| Sample.ID) |
| DKK1 | DTG_status + YrsonART | 448.71 | logvalue ~ DTG_status + YrsonART + (1 \| Sample.ID) |
| GMCSF | Age | 7.24 | logvalue ~ Age + (1 \| Sample.ID) |
| gp130 | Age + Sex | -604.38 | logvalue ~ Age + Sex + (1 \| Sample.ID) |
| GranzymeB | DTG_status + Sex + YrsonART | -96.70 | logvalue ~ DTG_status + Sex + YrsonART + (1 \| Sample.ID) |
| IFNγ | DTG_status | 394.20 | logvalue ~ DTG_status + (1 \| Sample.ID) |
| IL10 | DTG_status | 273.44 | logvalue ~ DTG_status + (1 \| Sample.ID) |
| IL12 | DTG_status + Sex + YrsonART | -470.64 | logvalue ~ DTG_status + Sex + YrsonART + (1 \| Sample.ID) |
| IL12p70 | Intercept only | 272.78 | logvalue ~ (1 \| Sample.ID) |
| IL13 | DTG_status | -47.81 | logvalue ~ DTG_status + (1 \| Sample.ID) |
| IL15 | Age | -193.63 | logvalue ~ Age + (1 \| Sample.ID) |
| IL17 | DTG_status | 322.48 | logvalue ~ DTG_status + (1 \| Sample.ID) |
| IL1β | DTG_status | 430.78 | logvalue ~ DTG_status + (1 \| Sample.ID) |
| IL2 | DTG_status + Sex | 57.67 | logvalue ~ DTG_status + Sex + (1 \| Sample.ID) |
| IL21 | YrsonART | -419.95 | logvalue ~ YrsonART + (1 \| Sample.ID) |
| IL2Rα | DTG_status | -59.31 | logvalue ~ DTG_status + (1 \| Sample.ID) |
| IL4 | DTG_status + Sex | 299.47 | logvalue ~ DTG_status + Sex + (1 \| Sample.ID) |
| IL5 | DTG_status | 484.08 | logvalue ~ DTG_status + (1 \| Sample.ID) |
| IL6 | Age | 345.64 | logvalue ~ Age + (1 \| Sample.ID) |
| IL7 | DTG_status + Sex + YrsonART | 452.05 | logvalue ~ DTG_status + Sex + YrsonART + (1 \| Sample.ID) |
| IL8 | DTG_status + YrsonART | 361.42 | logvalue ~ DTG_status + YrsonART + (1 \| Sample.ID) |
| MCP1 | Sex + YrsonART | -529.87 | logvalue ~ Sex + YrsonART + (1 \| Sample.ID) |
| MIF | DTG_status + Sex | 377.69 | logvalue ~ DTG_status + Sex + (1 \| Sample.ID) |
| MIP1α | DTG_status | 363.95 | logvalue ~ DTG_status + (1 \| Sample.ID) |
| MIP1β | YrsonART | -98.77 | logvalue ~ YrsonART + (1 \| Sample.ID) |
| MMP9 | Sex | 207.05 | logvalue ~ Sex + (1 \| Sample.ID) |
| PD1E1 | DTG_status + Sex | -386.02 | logvalue ~ DTG_status + Sex + (1 \| Sample.ID) |
| PD1E2 | DTG_status + Sex | -432.46 | logvalue ~ DTG_status + Sex + (1 \| Sample.ID) |
| Perforin | DTG_status | -692.45 | logvalue ~ DTG_status + (1 \| Sample.ID) |
| RANTES | DTG_status | 554.43 | logvalue ~ DTG_status + (1 \| Sample.ID) |
| sCD40L | DTG_status | 573.01 | logvalue ~ DTG_status + (1 \| Sample.ID) |
| Sclerostin | DTG_status | -447.90 | logvalue ~ DTG_status + (1 \| Sample.ID) |
| SDF1α | Intercept only | -393.25 | logvalue ~ (1 \| Sample.ID) |
| TGFβ1 | DTG_status + Sex | 448.18 | logvalue ~ DTG_status + Sex + (1 \| Sample.ID) |
| TIM3 | DTG_status | -271.09 | logvalue ~ DTG_status + (1 \| Sample.ID) |
| TNFα | Age + DTG_status | 197.30 | logvalue ~ Age + DTG_status + (1 \| Sample.ID) |

**Table S2. Demographic data from the subset of Rakai LVR cohort participants selected for flow cytometry.**

| Characteristic | n=24 | |
| --- | --- | --- |
| Switched to DTG (n, %) | 24 | (100.0%) |
| HIV-1 subtype (n, %) |  |  |
| D | 15 | (62.5%) |
| A1 | 3 | (12.5%) |
| Recombinant | 6 | (25.0%) |
| Age at baseline, years | 44 | (41.1-48.5) |
| Time on ART at baseline, years | 9.4 | (8.3-10.9) |
| Sex |  |  |
| Female | 15 | (62.5%) |
| Male | 9 | (37.5%) |
| Nadir CD4, cell/mm3 | 175.5 | (106.5-213.8) |
| Pre-ART viral load, log10 copies/mL | 4.7 | (4.3-5.3) |
| Unknown | 5 | (20.8%) |
| Observation time, years | 3.1 | (1.9-4.0) |
| Pre-DTG | 1.4 | (0.6-2.5) |
| Post-DTG | 1.8 | (1.3-1.9) |
| Pre-DTG visits | 1 | (1.0-2.0) |
| Post-DTG visits | 2 | (2.0-2.0) |

*Median and interquartile range are presented unless otherwise stated. DTG = dolutegravir; ART = antiretroviral therapy.*

**Table S3. Flow cytometry antibodies for the broad immunophenotyping panel.**

| Marker | Fluorophore | Vendor | Catalog # | Clone | uL/test |
| --- | --- | --- | --- | --- | --- |
| Surface | | | | | |
| CD33 | BV570 | Biolegend | 303417 | WM53 | 2.0 |
| CD11c | BV480 | Biolegend | 566135 | B-ly6 | 2.0 |
| CD123 | APC | Biolegend | 306012 | 6H6 | 2.0 |
| CD25 | BV510 | BD Biosciences | 563352 | M-A251 | 2.0 |
| CCR7 | BV650 | Biolegend | 353234 | G043H7 | 2.0 |
| LOX1 | BV421 | Biolegend | 358610 | 15C4 | 2.0 |
| KLRG1 | TRPE | BD Biosciences | 565393 | 2F1 | 2.0 |
| CD38 | BV711 | BD Biosciences | 563965 | HIT2 | 1.25 |
| CD19 | APC-Cy7 | Biolegend | 363010 | SJ25C1 | 1.0 |
| CD56 | APC-Cy7 | Biolegend | 362512 | 5.1H11 | 1.0 |
| HLA-DR | BV750 | Biolegend | 307672 | L243 | 1.0 |
| CD3 | BUV661 | BD Biosciences | 612964 | UCHT1 | 1.0 |
| CD4 | BUV395 | BD Biosciences | 612936 | SK3 | 1.0 |
| CD8 | BUV737 | BD Biosciences | 612754 | SK1 | 1.0 |
| CD16 | BUV785 | Biolegend | 302046 | 3G8 | 1.0 |
| CD14 | BUV805 | BD Biosciences | 612902 | M5E2 | 1.0 |
| CD86 | BV605 | Biolegend | 374214 | BU63 | 1.0 |
| CD45RA | BUV563 | BD Biosciences | 612926 | HI100 | 1.0 |
| CD15 | BUV395 | BD Biosciences | 563872 | HI98 | 1.0 |
| CD27 | Spark NIR | Biolegend | 302856 | O323 | 1.0 |
| PD1 | BUV615 | BD Biosciences | 612991 | EH12.1 | 1.0 |
| CD21 | PeCy5 | BD Biosciences | 551064 | B-ly4 | 0.625 |
| L/D | Zombie NIR | Biolegend | 423105 | N/A | 1.430556 |
| Intracellular staining (ICS) | | | | | |
| FOXP3 | PacBlue | Biolegend | 320116 | 206D | 2.0 |
| Ki67 | Pe-Cy7 | Biolegend | 350526 | Ki-67 | 0.5 |
| CPT1a | AF488 | Abcam | Ab171449 | 8F6AE9 | 0.5 |
| HK2 | Alexa 680 | Abcam | Ab228819 | EPR20839 | 0.5 |
| Tomm20 | AF405 | Abcam | Ab210047 | EPR15581-54 | 0.2 |
| GLUT1 | Alexa 647 | Abcam | Ab195020 | EPR3915 | 0.2 |
| VDAC1 | AF532 | Abcam | Ab14734 | 20B12AF2 | 0.5 |

**Table S4. Akaike’s information criterion (AIC) results for the broad immunophenotyping of peripheral blood mononuclear cells.**

| Marker | Selected Fixed Effects | AIC | Formula |
| --- | --- | --- | --- |
| CD4+/NonTregs/propTCM | Age + Group + YrsonART | -28.68 | logvalue ~ Age + Group + YrsonART + (1 \| Participant) |
| CD4+/NonTregs/propTEMRA | DTG_status + Group + DTG_status:Group | -33.25 | logvalue ~ DTG_status + Group + (1 \| Participant) + DTG_status:Group |
| CD4+/NonTregs/propTEM | Age + DTG_status + Group + YrsonART | -31.95 | logvalue ~ Age + DTG_status + Group + YrsonART + (1 \| Participant) |
| CD4+/NonTregs/propNaive | DTG_status | -35.13 | logvalue ~ DTG_status + (1 \| Participant) |
| CD8+/propTCM | Sex | -33.80 | logvalue ~ Sex + (1 \| Participant) |
| CD8+/propTEMRA | DTG_status | -35.13 | logvalue ~ DTG_status + (1 \| Participant) |
| CD8+/propTEM | Intercept only | -33.17 | logvalue ~ (1 \| Participant) |
| CD8+/propNaive | DTG_status | -35.13 | logvalue ~ DTG_status + (1 \| Participant) |
| NK/propCD56bright | DTG_status + Sex | -35.87 | logvalue ~ DTG_status + Sex + (1 \| Participant) |
| NK/propCD56dim | Age + DTG_status + Sex | -33.87 | logvalue ~ Age + DTG_status + Sex + (1 \| Participant) |
| propNK | DTG_status + Group | -34.42 | logvalue ~ DTG_status + Group + (1 \| Participant) |
| propCD8+ | DTG_status + Sex | -35.87 | logvalue ~ DTG_status + Sex + (1 \| Participant) |
| propCD4+ | DTG_status + Sex | -35.87 | logvalue ~ DTG_status + Sex + (1 \| Participant) |
| propB | DTG_status + Sex | -35.87 | logvalue ~ DTG_status + Sex + (1 \| Participant) |

**Table S5. Flow cytometry antibodies for the T cell panel after polyclonal activation.**

| Marker | Fluorophore | Vendor | Catalog # | Clone | uL/test |
| --- | --- | --- | --- | --- | --- |
| Surface | | | | | |
| L/D | Zombie NIR | Biolegend | 423105 | N/A | 1.4306 |
| CCR7 | BUV395 | BD Biosciences | 749655 | 2-L1-A | 2.5 |
| CXCR3 | BV650 | BD Biosciences | 740603 | 1C6 | 2.5 |
| CD69 | BV605 | Biolegend | 310938 | FN50 | 2.0 |
| KLRG1 | PE-CF594 | BD Biosciences | 565393 | 2F1 | 1.25 |
| CD25 | BUV563 | BD Biosciences | 612918 | 2A3 | 1.25 |
| PD-1 | BUV661 | BD Biosciences | 750260 | EH12.1 | 1.25 |
| TIM-3 | BUV737 | BD Biosciences | 748820 | 7D3 | 1.25 |
| CD28 | BV570 | BD Biosciences | Custom | RF8B2 | 1.25 |
| CD127 | PeCy5 | BD Biosciences | Custom | HIL-7R-M21 | 0.625 |
| CD4 | BUV805 | BD Biosciences | 612887 | SK3 | 0.625 |
| CD45RA | APC-H7 | BD Biosciences | 560674 | HI100 | 0.3125 |
| TIGIT | BV660 | BD Biosciences | Custom | 741182 | 0.1563 |
| OX40 | BV711 | BD Biosciences | 563664 | ACT35 | 0.1563 |
| CD27 | BV786 | BD Biosciences | 563327 | L128 | 0.1563 |
| CD8a | BV510 | Biolegend | 300934 | HIT8a | 0.0788 |
| CXCR5 | BV790 | BD Biosciences | Custom | B27 | 0.0197 |
| Intracellular staining (ICS) | | | | | |
| IL21 | PE | Biolegend | 513004 | 3A3-N2 | 1.0 |
| HK2* | AF680 | Abcam | Ab228819 | EPR20839 | 0.625 |
| TCF1 | AF488 | R&D Systems | IC8224G | 812145 | 0.625 |
| IL2 | BV421 | BD Biosciences | 564164 | MQ1-17H12 | 0.625 |
| TNF | BV750 | BD Biosciences | 566359 | Mab11 | 0.3125 |
| CPT1a* | PE-Cy5.5 | Abcam | Ab128568 | 8F6AE9 | 0.031 |
| Tomm20 | AF405 | Abcam | Ab210047 | EPR15581-54 | 0.1 |
| GLUT1 | Alexa647 | Abcam | Ab195020 | EPR3915 | 0.1 |
| CD3 | BUV496 | BD Biosciences | 612940 | UCHT-1 | 0.0625 |
| IFNg | BV700 | BD Biosciences | 566394 | B27 | 0.039 |
| VDAC1** | AF532 | Abcam | Ab14734 | 20B12AF2 | 0.5 |

**Self-conjugated using Abcam Lightning Link Conjugation kits (ab201804, ab102899)*

***Self-conjugated using Thermo Fisher Alexa Fluor Antibody labeling kit (A20182)*

**Table S6. Akaike’s information criterion (AIC) results for the T-cell panel.**

| Marker | Selected Fixed Effects | AIC | Formula |
| --- | --- | --- | --- |
| CD4_IFNg_prop_parent | DTG_status | -151.90 | logvalue ~ DTG_status + (1 \| Participant) |
| CD4_TNF_prop_parent | DTG_status + Sex | -156.93 | logvalue ~ DTG_status + Sex + (1 \| Participant) |
| CD4_IL2_prop_parent | DTG_status + Sex | -156.93 | logvalue ~ DTG_status + Sex + (1 \| Participant) |
| CD4_PD1_prop_total | DTG_status + Group + YrsonART + DTG_status:Group | -145.90 | logvalue ~ DTG_status + Group + YrsonART + (1 \| Participant) + DTG_status:Group |
| CD4_TIM3_prop_total | DTG_status | -151.90 | logvalue ~ DTG_status + (1 \| Participant) |
| CD8_IFNg_prop_parent | DTG_status + Group + Sex + YrsonART | -154.67 | logvalue ~ DTG_status + Group + Sex + YrsonART + (1 \| Participant) |
| CD8_TNF_prop_parent | Age + DTG_status | -151.37 | logvalue ~ Age + DTG_status + (1 \| Participant) |
| CD8_IL2_prop_parent | DTG_status + Group + Sex + DTG_status:Group | -153.31 | logvalue ~ DTG_status + Group + Sex + (1 \| Participant) + DTG_status:Group |
| CD8_PD1_prop_total | DTG_status + YrsonART | -150.16 | logvalue ~ DTG_status + YrsonART + (1 \| Participant) |
| CD8_TIM3_prop_total | DTG_status | -151.90 | logvalue ~ DTG_status + (1 \| Participant) |
| rCD4_prop_total | DTG_status + Sex | -156.93 | logvalue ~ DTG_status + Sex + (1 \| Participant) |

**Table S7. PROGENy signaling pathway activity inference of the dolutegravir (DTG) versus vehicle contrast in primary CD4+ T cells.**

| Pathway | Score | pvalue | padj | Contrast |
| --- | --- | --- | --- | --- |
| PI3K | 5.11 | 0.000 | 0.000 | DTG_vs_Vehicle |
| TGFb | 4.97 | 0.000 | 0.000 | DTG_vs_Vehicle |
| MAPK | 3.63 | 0.000 | 0.001 | DTG_vs_Vehicle |
| Androgen | 2.17 | 0.030 | 0.084 | DTG_vs_Vehicle |
| TNFa | 1.88 | 0.060 | 0.141 | DTG_vs_Vehicle |
| EGFR | 1.73 | 0.083 | 0.166 | DTG_vs_Vehicle |
| VEGF | 1.63 | 0.104 | 0.167 | DTG_vs_Vehicle |
| Estrogen | 1.44 | 0.151 | 0.212 | DTG_vs_Vehicle |
| Hypoxia | 1.01 | 0.312 | 0.364 | DTG_vs_Vehicle |
| NFkB | -0.10 | 0.923 | 0.923 | DTG_vs_Vehicle |
| Trail | -0.41 | 0.682 | 0.735 | DTG_vs_Vehicle |
| JAK-STAT | -1.30 | 0.195 | 0.249 | DTG_vs_Vehicle |
| p53 | -1.61 | 0.108 | 0.167 | DTG_vs_Vehicle |
| WNT | -3.32 | 0.001 | 0.003 | DTG_vs_Vehicle |

**Table S8. Complete list of all R packages used.**

| Category | Package | Version |
| --- | --- | --- |
| Data handling | dplyr | 1.2.1 |
|  | tidyr | 1.3.2 |
|  | tibble | 3.3.1 |
|  | purrr | 1.2.2 |
|  | stringr | 1.6.0 |
|  | readr | 2.2.0 |
|  | reshape2 | 1.4.5 |
|  | forcats | 1.0.1 |
| Mixed models / statistics | lme4 | 2.0-6 |
|  | lmerTest | 3.2-1 |
|  | emmeans | 2.0.4 |
|  | MuMIn | 1.48.19 |
|  | broom.mixed | 0.2.9.7 |
| RNA-seq / enrichment | DESeq2 | 1.52.0 |
|  | clusterProfiler | 4.20.0 |
|  | msigdbr | 26.1.0 |
|  | org.Hs.eg.db | 3.23.1 |
|  | AnnotationDbi | 1.74.0 |
|  | GOSemSim | 2.38.3 |
|  | enrichplot | 1.32.0 |
| PROGENy / TF inference | decoupleR | 2.17.0 |
|  | dorothea | 1.23.0 |
| Plotting | ggplot2 | 4.0.3 |
|  | ggpubr | 1.0.0 |
|  | ggrepel | 0.9.8 |
|  | ggh4x | 0.3.1 |
|  | ggnewscale | 0.5.2 |
|  | cowplot | 1.2.0 |
|  | scales | 1.4.0 |
|  | ComplexHeatmap | 2.28.0 |
|  | circlize | 0.4.18 |

**Table S9. Pre-specified terms for reduced redundancy of Gene Ontology Biological Process (GO-BP) network categorization terms.**

| # | Keyword / term |
| --- | --- |
| 1 | interferon |
| 2 | response to virus |
| 3 | defense response |
| 4 | antigen |
| 5 | MHC |
| 6 | T-cell / T cell / T cells |
| 7 | T-helper |
| 8 | interleukin |
| 9 | toll-like |
| 10 | G protein-coupled |
| 11 | calcium |
| 12 | WNT |
| 13 | type 2 immune |
| 14 | lymphocyte |
| 15 | leukocyte |
| 16 | cytokine |
| 17 | tumor necrosis factor |
| 18 | NF-kappa |
| 19 | JAK |
| 20 | STAT |
| 21 | immune |
| 22 | inflammatory |
| 23 | chemotaxis |
| 24 | cell adhesion |
| 25 | unfolded protein |
| 26 | endoplasmic reticulum |
| 27 | ER stress |
| 28 | protein folding |
| 29 | protein processing |
| 30 | lipid |
| 31 | cholesterol |
| 32 | sterol |
| 33 | fatty acid |
| 34 | metabolic |
| 35 | oxidative phosphorylation |
| 36 | mitochond- |
| 37 | mTOR |
