## Supplementary figures and images for "Switching to dolutegravir transiently increases immune activation and HIV-1 latency reversal"

### Supplemental Figures

#### Figure S1.

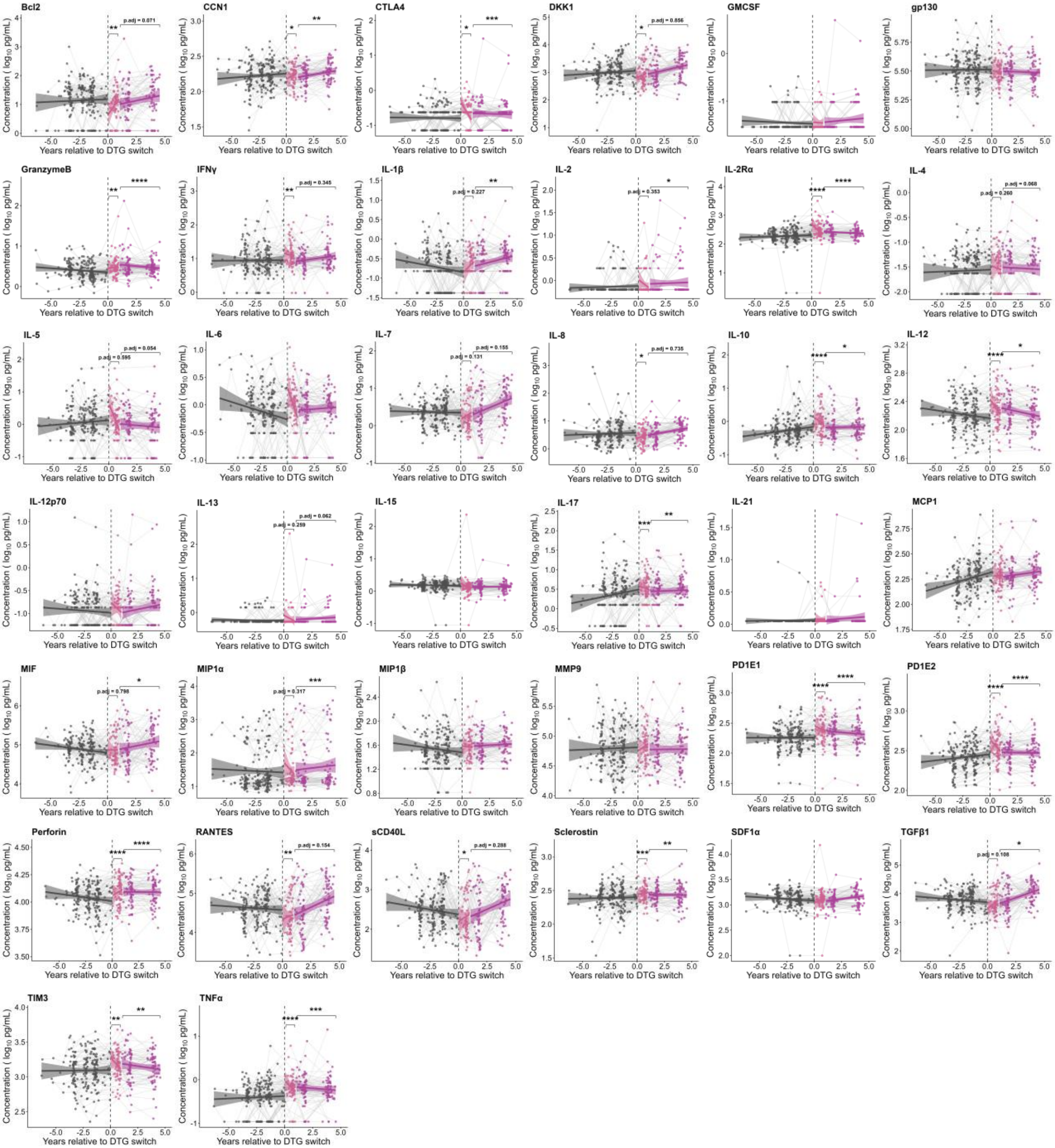

Bcl2
** p.adj = 0.071
Concentration ( $log_{10}$ pg/mL)
4 3 2 1 0
-5.0 -2.5 0.0 2.5 5.0
Years relative to DTG switch

CCN1
* **
Concentration ( $log_{10}$ pg/mL)
3.0 2.5 2.0 1.5
-5.0 -2.5 0.0 2.5 5.0
Years relative to DTG switch

CTLA4
* ***
Concentration ( $log_{10}$ pg/mL)
2 1 0 -1
-5.0 -2.5 0.0 2.5 5.0
Years relative to DTG switch

DKK1
* p.adj = 0.856
Concentration ( $log_{10}$ pg/mL)
5 4 3 2 1
-5.0 -2.5 0.0 2.5 5.0
Years relative to DTG switch

GMCSF
Concentration ( $log_{10}$ pg/mL)
0 -1
-5.0 -2.5 0.0 2.5 5.0
Years relative to DTG switch

gp130
Concentration ( $log_{10}$ pg/mL)
5.75 5.50 5.25 5.00
-5.0 -2.5 0.0 2.5 5.0
Years relative to DTG switch

GranzymeB
** ****
Concentration ( $log_{10}$ pg/mL)
2 1 0
-5.0 -2.5 0.0 2.5 5.0
Years relative to DTG switch

IFNγ
** p.adj = 0.345
Concentration ( $log_{10}$ pg/mL)
3 2 1 0
-5.0 -2.5 0.0 2.5 5.0
Years relative to DTG switch

IL-1β
p.adj = 0.227 **
Concentration ( $log_{10}$ pg/mL)
1.5 1.0 0.5 0.0 -0.5 -1.0 -1.5
-5.0 -2.5 0.0 2.5 5.0
Years relative to DTG switch

IL-2
p.adj = 0.353 *
Concentration ( $log_{10}$ pg/mL)
2.0 1.5 1.0 0.5 0.0
-5.0 -2.5 0.0 2.5 5.0
Years relative to DTG switch

IL-2Rα
**** ****
Concentration ( $log_{10}$ pg/mL)
4 3 2 1
-5.0 -2.5 0.0 2.5 5.0
Years relative to DTG switch

IL-4
p.adj = 0.260 p.adj = 0.068
Concentration ( $log_{10}$ pg/mL)
0.0 -0.5 -1.0 -1.5 -2.0
-5.0 -2.5 0.0 2.5 5.0
Years relative to DTG switch

IL-5
p.adj = 0.595 p.adj = 0.054
Concentration ( $log_{10}$ pg/mL)
2 1 0 -1
-5.0 -2.5 0.0 2.5 5.0
Years relative to DTG switch

IL-6
Concentration ( $log_{10}$ pg/mL)
1.0 0.5 0.0 -0.5 -1.0
-5.0 -2.5 0.0 2.5 5.0
Years relative to DTG switch

IL-7
p.adj = 0.131 p.adj = 0.155
Concentration ( $log_{10}$ pg/mL)
2 1 0 -1
-5.0 -2.5 0.0 2.5 5.0
Years relative to DTG switch

IL-8
* p.adj = 0.735
Concentration ( $log_{10}$ pg/mL)
3 2 1 0
-5.0 -2.5 0.0 2.5 5.0
Years relative to DTG switch

IL-10
**** *
Concentration ( $log_{10}$ pg/mL)
2 1 0 -1
-5.0 -2.5 0.0 2.5 5.0
Years relative to DTG switch

IL-12
**** *
Concentration ( $log_{10}$ pg/mL)
3.2 2.8 2.4 2.0 1.6
-5.0 -2.5 0.0 2.5 5.0
Years relative to DTG switch

IL-12p70
Concentration ( $log_{10}$ pg/mL)
1.0 0.5 0.0 -0.5 -1.0
-5.0 -2.5 0.0 2.5 5.0
Years relative to DTG switch

IL-13
p.adj = 0.259 p.adj = 0.062
Concentration ( $log_{10}$ pg/mL)
2 1 0
-5.0 -2.5 0.0 2.5 5.0
Years relative to DTG switch

IL-15
Concentration ( $log_{10}$ pg/mL)
2 1 0 -1
-5.0 -2.5 0.0 2.5 5.0
Years relative to DTG switch

IL-17
*** **
Concentration ( $log_{10}$ pg/mL)
2.5 2.0 1.5 1.0 0.5 0.0 -0.5
-5.0 -2.5 0.0 2.5 5.0
Years relative to DTG switch

IL-21
Concentration ( $log_{10}$ pg/mL)
1.5 1.0 0.5 0.0
-5.0 -2.5 0.0 2.5 5.0
Years relative to DTG switch

MCP1
Concentration ( $log_{10}$ pg/mL)
2.75 2.50 2.25 2.00 1.75
-5.0 -2.5 0.0 2.5 5.0
Years relative to DTG switch

MIF
p.adj = 0.798 *
Concentration ( $log_{10}$ pg/mL)
6 5 4
-5.0 -2.5 0.0 2.5 5.0
Years relative to DTG switch

MIP1α
p.adj = 0.317 ***
Concentration ( $log_{10}$ pg/mL)
4 3 2 1
-5.0 -2.5 0.0 2.5 5.0
Years relative to DTG switch

MIP1β
Concentration ( $log_{10}$ pg/mL)
2.4 2.0 1.6 1.2 0.8
-5.0 -2.5 0.0 2.5 5.0
Years relative to DTG switch

MMP9
Concentration ( $log_{10}$ pg/mL)
5.5 5.0 4.5 4.0
-5.0 -2.5 0.0 2.5 5.0
Years relative to DTG switch

PD1E1
**** ****
Concentration ( $log_{10}$ pg/mL)
3.0 2.5 2.0 1.5
-5.0 -2.5 0.0 2.5 5.0
Years relative to DTG switch

PD1E2
**** ****
Concentration ( $log_{10}$ pg/mL)
3.0 2.5 2.0
-5.0 -2.5 0.0 2.5 5.0
Years relative to DTG switch

Perforin
**** ****
Concentration ( $log_{10}$ pg/mL)
4.50 4.25 4.00 3.75 3.50
-5.0 -2.5 0.0 2.5 5.0
Years relative to DTG switch

RANTES
** p.adj = 0.154
Concentration ( $log_{10}$ pg/mL)
6 5 4
-5.0 -2.5 0.0 2.5 5.0
Years relative to DTG switch

sCD40L
* p.adj = 0.288
Concentration ( $log_{10}$ pg/mL)
4 3 2
-5.0 -2.5 0.0 2.5 5.0
Years relative to DTG switch

Sclerostin
*** **
Concentration ( $log_{10}$ pg/mL)
3.0 2.5 2.0 1.5
-5.0 -2.5 0.0 2.5 5.0
Years relative to DTG switch

SDF1α
Concentration ( $log_{10}$ pg/mL)
4.0 3.5 3.0 2.5 2.0
-5.0 -2.5 0.0 2.5 5.0
Years relative to DTG switch

TGFβ1
p.adj = 0.108 *
Concentration ( $log_{10}$ pg/mL)
5 4 3 2
-5.0 -2.5 0.0 2.5 5.0
Years relative to DTG switch

TIM3
** **
Concentration ( $log_{10}$ pg/mL)
4.0 3.5 3.0 2.5
-5.0 -2.5 0.0 2.5 5.0
Years relative to DTG switch

TNFα
**** ***
Concentration ( $log_{10}$ pg/mL)
1 0 -1
-5.0 -2.5 0.0 2.5 5.0
Years relative to DTG switch

Figure S2.

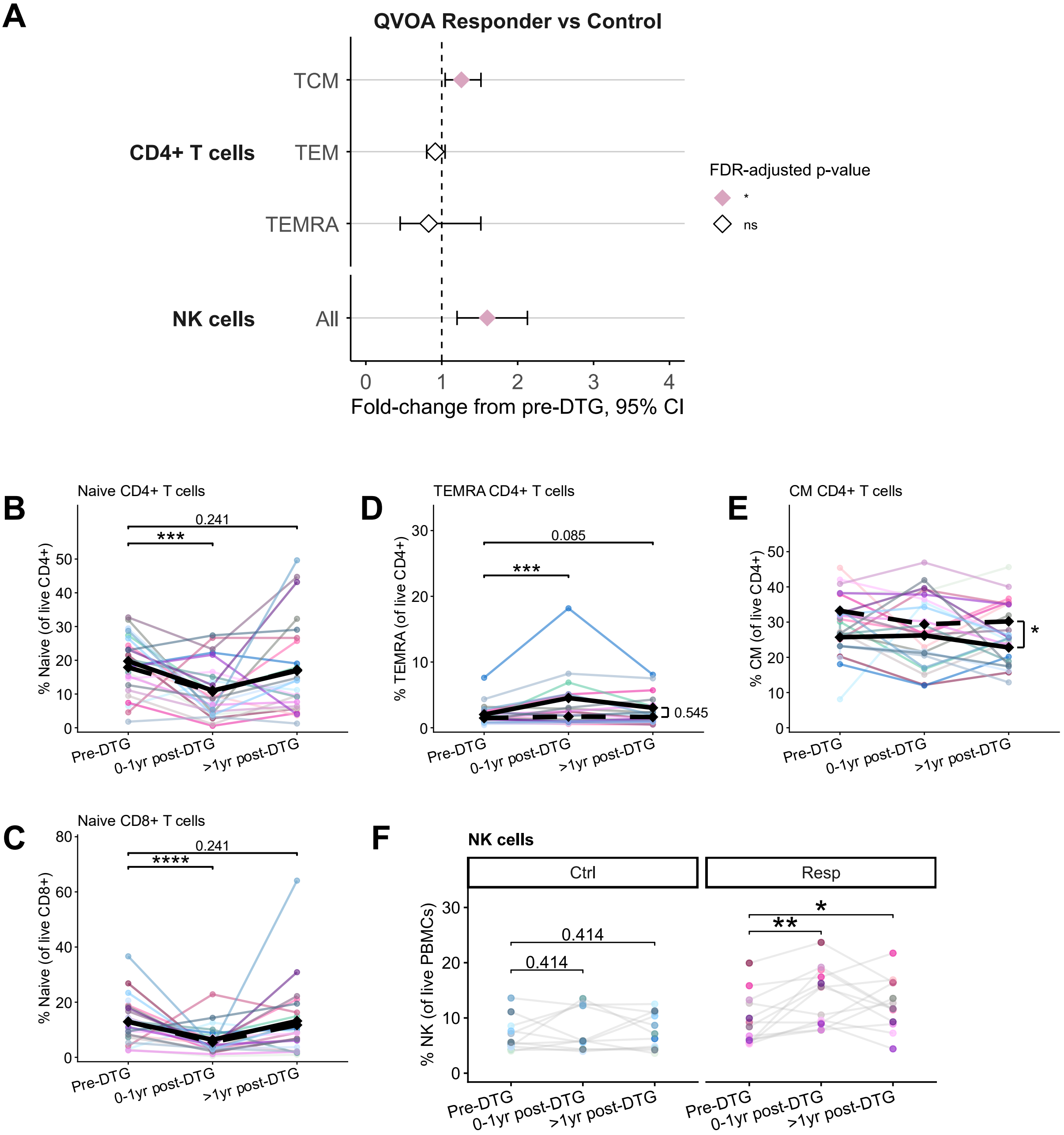


A
QVOA Responder vs Control
CD4+ T cells
TCM
TEM
TEMRA
NK cells
All
0 1 2 3 4
Fold-change from pre-DTG, 95% CI
FDR-adjusted p-value
*
ns

B
Naive CD4+ T cells
% Naive (of live CD4+)
50
40
30
20
10
0
0.241
***
Pre-DTG
0-1yr post-DTG
>1yr post-DTG

D
TEMRA CD4+ T cells
% TEMRA (of live CD4+)
30
20
10
0
0.085
***
0.545
Pre-DTG
0-1yr post-DTG
>1yr post-DTG

E
CM CD4+ T cells
% CM (of live CD4+)
50
40
30
20
10
0
*
Pre-DTG
0-1yr post-DTG
>1yr post-DTG

C
Naive CD8+ T cells
% Naive (of live CD8+)
80
60
40
20
0
0.241
****
Pre-DTG
0-1yr post-DTG
>1yr post-DTG

F
NK cells
% NK (of live PBMCs)
30
20
10
0
Ctrl
0.414
0.414
Pre-DTG
0-1yr post-DTG
>1yr post-DTG
Resp
*
**
Pre-DTG
0-1yr post-DTG
>1yr post-DTG

Figure S3.

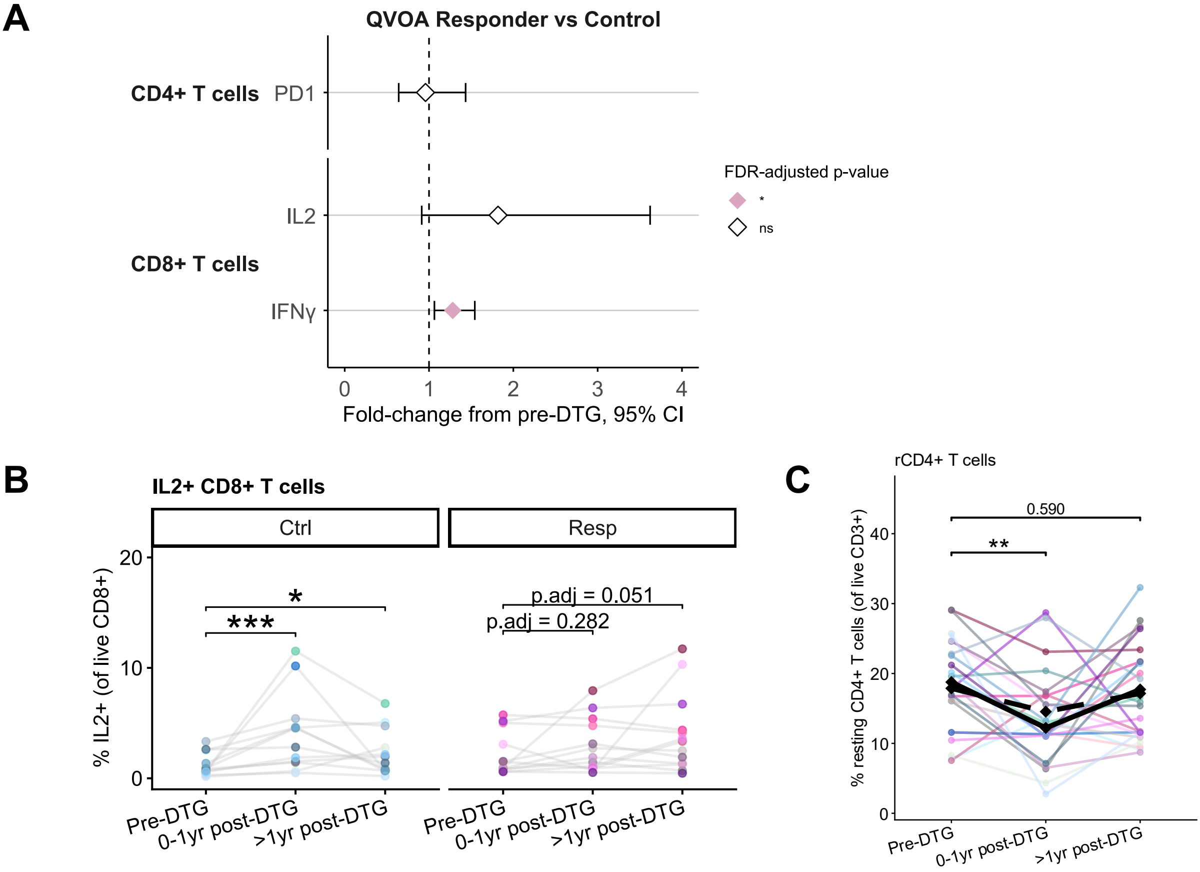


A
QVOA Responder vs Control
CD4+ T cells
PD1
CD8+ T cells
IL2
IFNγ
0 1 2 3 4
Fold-change from pre-DTG, 95% CI
FDR-adjusted p-value
*
ns
B
IL2+ CD8+ T cells
Ctrl
Resp
% IL2+ (of live CD8+)
20
10
0
*
***
p.adj = 0.051
p.adj = 0.282
Pre-DTG
0-1yr post-DTG
>1yr post-DTG
Pre-DTG
0-1yr post-DTG
>1yr post-DTG
C
rCD4+ T cells
% resting CD4+ T cells (of live CD3+)
40
30
20
10
0
0.590
**
Pre-DTG
0-1yr post-DTG
>1yr post-DTG

Figure S4.

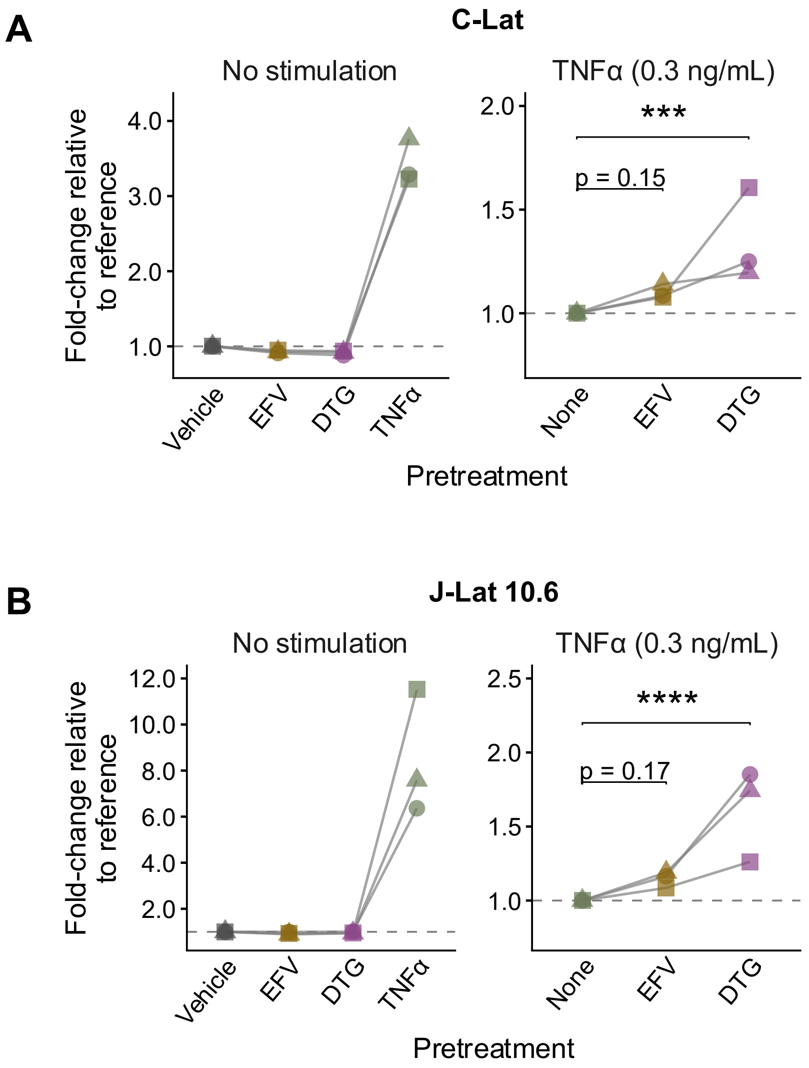

A
C-Lat
No stimulation
Fold-change relative to reference
4.0
3.0
2.0
1.0
Vehicle
EFV
DTG
TNFα
TNFα (0.3 ng/mL)
2.0
1.5
1.0
***
p = 0.15
None
EFV
DTG
Pretreatment
B
J-Lat 10.6
No stimulation
Fold-change relative to reference
12.0
10.0
8.0
6.0
4.0
2.0
Vehicle
EFV
DTG
TNFα
TNFα (0.3 ng/mL)
2.5
2.0
1.5
1.0
****
p = 0.17
None
EFV
DTG
Pretreatment

Figure S5.

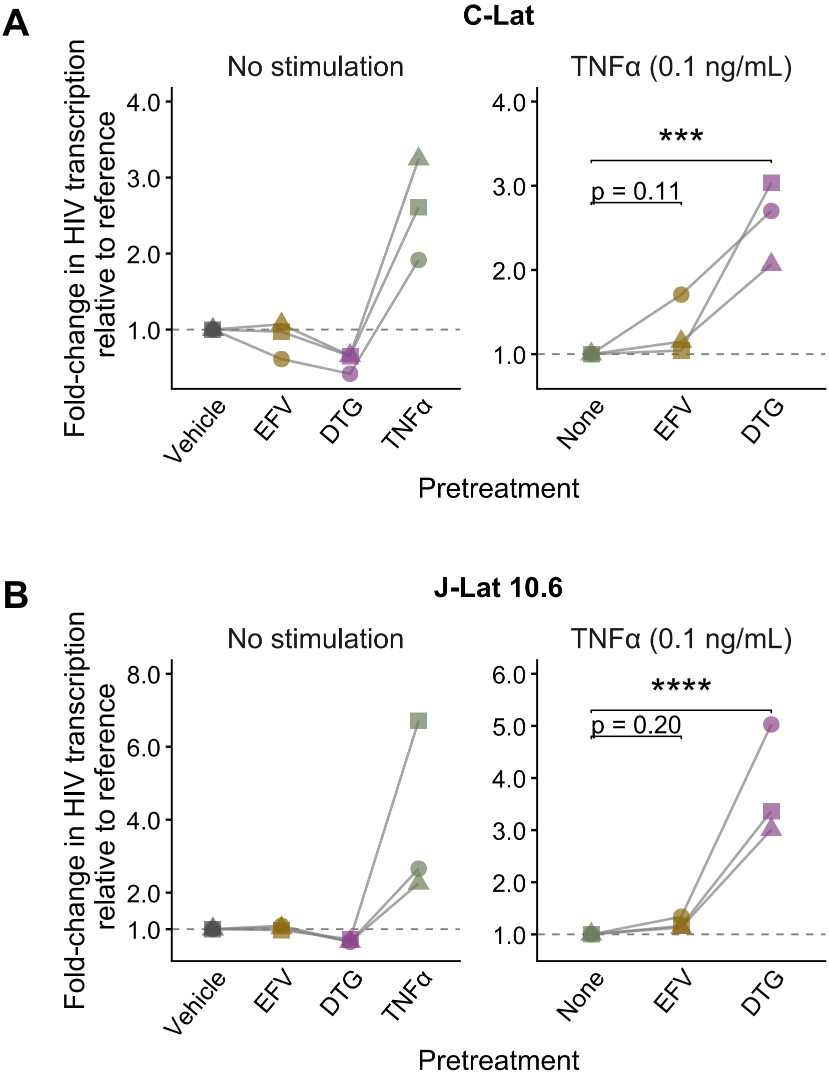

A
C-Lat
Fold-change in HIV transcription relative to reference
No stimulation
4.0
3.0
2.0
1.0
Vehicle
EFV
DTG
TNFα
TNFα (0.1 ng/mL)
4.0
3.0
2.0
1.0
***
p = 0.11
None
EFV
DTG
Pretreatment
B
J-Lat 10.6
Fold-change in HIV transcription relative to reference
No stimulation
8.0
6.0
4.0
2.0
1.0
Vehicle
EFV
DTG
TNFα
TNFα (0.1 ng/mL)
6.0
5.0
4.0
3.0
2.0
1.0
****
p = 0.20
None
EFV
DTG
Pretreatment

Figure S6.

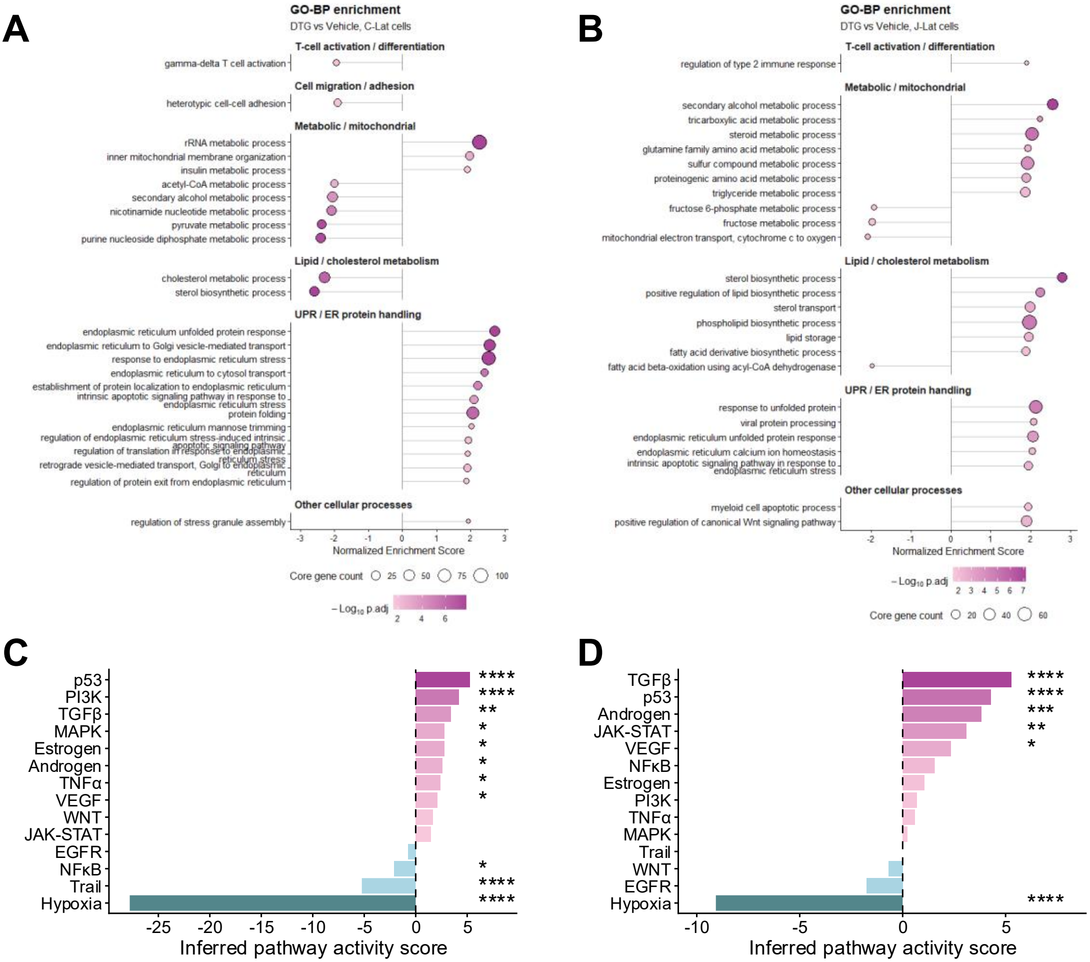


A
GO-BP enrichment
DTG vs Vehicle, C-Lat cells
T-cell activation / differentiation
gamma-delta T cell activation
Cell migration / adhesion
heterotypic cell-cell adhesion
Metabolic / mitochondrial
rRNA metabolic process
inner mitochondrial membrane organization
insulin metabolic process
acetyl-CoA metabolic process
secondary alcohol metabolic process
nicotinamide nucleotide metabolic process
pyruvate metabolic process
purine nucleoside diphosphate metabolic process
Lipid / cholesterol metabolism
cholesterol metabolic process
sterol biosynthetic process
UPR / ER protein handling
endoplasmic reticulum unfolded protein response
endoplasmic reticulum to Golgi vesicle-mediated transport
response to endoplasmic reticulum stress
endoplasmic reticulum to cytosol transport
establishment of protein localization to endoplasmic reticulum
intrinsic apoptotic signaling pathway in response to endoplasmic reticulum stress
protein folding
endoplasmic reticulum mannose trimming
regulation of endoplasmic reticulum stress-induced intrinsic apoptotic signaling pathway
regulation of translation in response to endoplasmic reticulum stress
retrograde vesicle-mediated transport, Golgi to endoplasmic reticulum
regulation of protein exit from endoplasmic reticulum
Other cellular processes
regulation of stress granule assembly
-3 -2 -1 0 1 2 3
Normalized Enrichment Score
Core gene count 25 50 75 100
$-\mathrm{Log}_{10}$ p.adj 2 4 6

B
GO-BP enrichment
DTG vs Vehicle, J-Lat cells
T-cell activation / differentiation
regulation of type 2 immune response
Metabolic / mitochondrial
secondary alcohol metabolic process
tricarboxylic acid metabolic process
steroid metabolic process
glutamine family amino acid metabolic process
sulfur compound metabolic process
proteinogenic amino acid metabolic process
triglyceride metabolic process
fructose 6-phosphate metabolic process
fructose metabolic process
mitochondrial electron transport, cytochrome c to oxygen
Lipid / cholesterol metabolism
sterol biosynthetic process
positive regulation of lipid biosynthetic process
sterol transport
phospholipid biosynthetic process
lipid storage
fatty acid derivative biosynthetic process
fatty acid beta-oxidation using acyl-CoA dehydrogenase
UPR / ER protein handling
response to unfolded protein
viral protein processing
endoplasmic reticulum unfolded protein response
endoplasmic reticulum calcium ion homeostasis
intrinsic apoptotic signaling pathway in response to endoplasmic reticulum stress
Other cellular processes
myeloid cell apoptotic process
positive regulation of canonical Wnt signaling pathway
-2 -1 0 1 2 3
Normalized Enrichment Score
$-\mathrm{Log}_{10}$ p.adj 2 3 4 5 6 7
Core gene count 20 40 60

C
p53 ****
PI3K ****
TGFβ **
MAPK *
Estrogen *
Androgen *
TNFα *
VEGF *
WNT
JAK-STAT
EGFR
NFκB *
Trail ****
Hypoxia ****
-25 -20 -15 -10 -5 0 5
Inferred pathway activity score

D
TGFβ ****
p53 ****
Androgen ***
JAK-STAT **
VEGF *
NFκB
Estrogen
PI3K
TNFα
MAPK
Trail
WNT
EGFR
Hypoxia ****
-10 -5 0 5
Inferred pathway activity score

#### Figure S7.

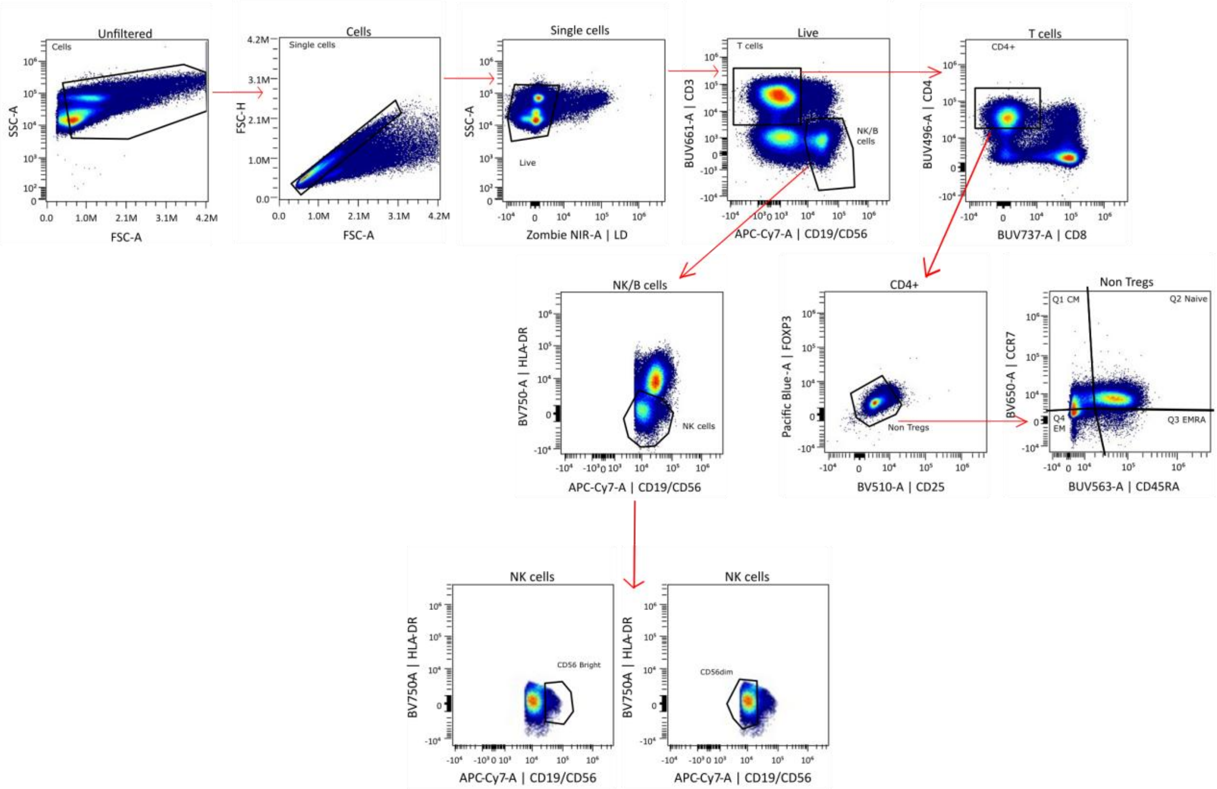

Unfiltered
Cells
SSC-A
$10^6$ $10^5$ $10^4$ $10^3$ $10^2$ 0
0.0 1.0M 2.1M 3.1M 4.2M
FSC-A

Cells
Single cells
FSC-H
4.2M 3.1M 2.1M 1.0M 0.0
0.0 1.0M 2.1M 3.1M 4.2M
FSC-A

Single cells
Live
SSC-A
$10^6$ $10^5$ $10^4$ $10^3$ $10^2$ 0
$-10^4$ 0 $10^4$ $10^5$ $10^6$
Zombie NIR-A | LD

Live
T cells
NK/B cells
BUV661-A | CD3
$10^6$ $10^5$ $10^4$ $10^3$ 0 $-10^3$ $-10^4$
$-10^4$ $-10^3$ 0 $10^3$ $10^4$ $10^5$ $10^6$
APC-Cy7-A | CD19/CD56

T cells
CD4+
BUV496-A | CD4
$10^6$ $10^5$ $10^4$ 0 $-10^4$
$-10^4$ 0 $10^4$ $10^5$ $10^6$
BUV737-A | CD8

NK/B cells
NK cells
BV750-A | HLA-DR
$10^6$ $10^5$ $10^4$ 0 $-10^4$
$-10^4$ $-10^3$ 0 $10^3$ $10^4$ $10^5$ $10^6$
APC-Cy7-A | CD19/CD56

CD4+
Non Tregs
Pacific Blue-A | FOXP3
$10^6$ $10^5$ $10^4$ 0 $-10^4$
$-10^4$ 0 $10^4$ $10^5$ $10^6$
BV510-A | CD25

Non Tregs
Q1 CM
Q2 Naive
Q4 EM
Q3 EMRA
BV650-A | CCR7
$10^6$ $10^5$ $10^4$ 0 $-10^4$
$-10^4$ 0 $10^4$ $10^5$ $10^6$
BUV563-A | CD45RA

NK cells
CD56 Bright
BV750A | HLA-DR
$10^6$ $10^5$ $10^4$ 0 $-10^4$
$-10^4$ $-10^3$ 0 $10^3$ $10^4$ $10^5$ $10^6$
APC-Cy7-A | CD19/CD56

NK cells
CD56dim
BV750A | HLA-DR
$10^6$ $10^5$ $10^4$ 0 $-10^4$
$-10^4$ $-10^3$ 0 $10^3$ $10^4$ $10^5$ $10^6$
APC-Cy7-A | CD19/CD56

Figure S8.

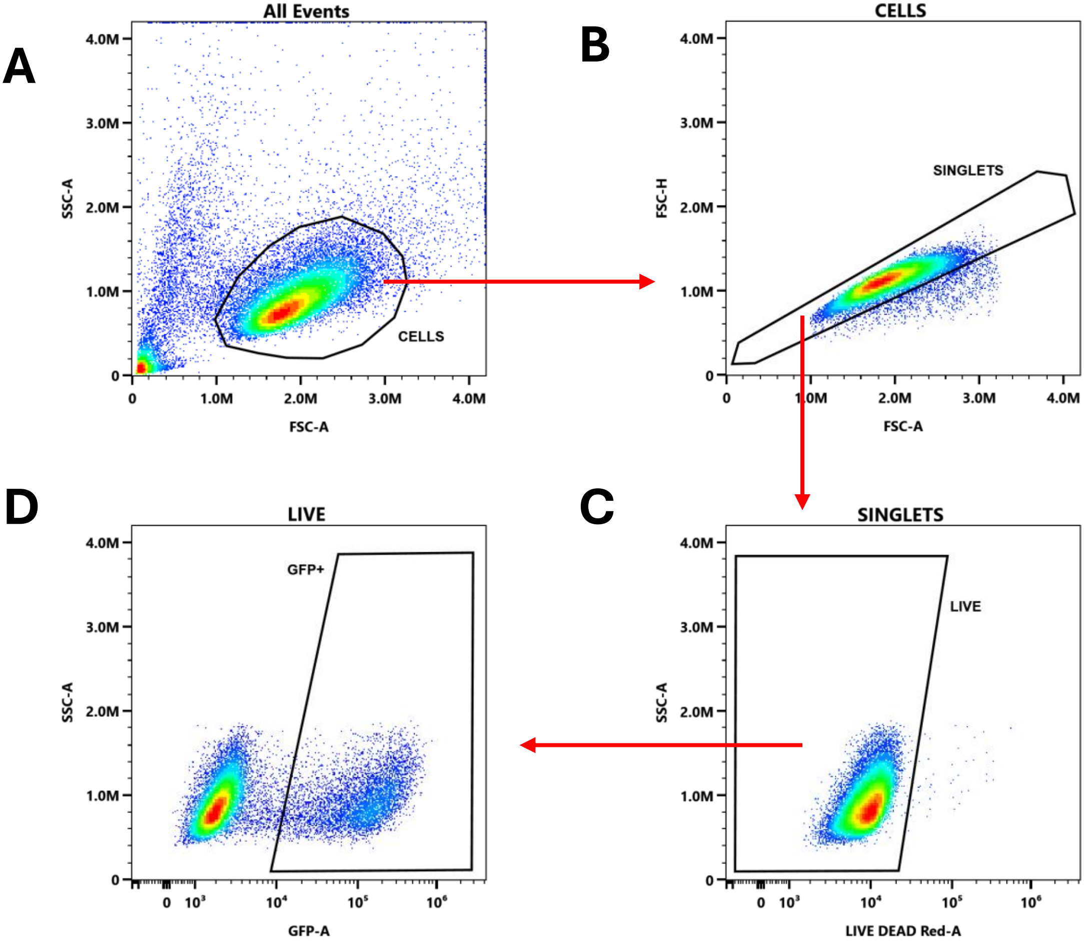


A
All Events
SSC-A
4.0M
3.0M
2.0M
1.0M
0
CELLS
0
1.0M
2.0M
3.0M
4.0M
FSC-A
B
CELLS
FSC-H
4.0M
3.0M
2.0M
1.0M
0
SINGLETS
0
1.0M
2.0M
3.0M
4.0M
FSC-A
D
LIVE
SSC-A
4.0M
3.0M
2.0M
1.0M
0
GFP+
0
$10^3$
$10^4$
$10^5$
$10^6$
GFP-A
C
SINGLETS
SSC-A
4.0M
3.0M
2.0M
1.0M
0
LIVE
0
$10^3$
$10^4$
$10^5$
$10^6$
LIVE DEAD Red-A
